# A digital molecular microscope reveals coordinated secretion dynamics in CAR-T serial killing

**DOI:** 10.64898/2026.12.23.776296

**Authors:** Yujing Song, Yifei Fang, Ruohan Wang, Haoran Zhou, Xin Yu, Christopher Buglino, Peiwen Peng, Rongjin Zhao, Liantianyun Zhu, Jessie Huang, Lunan Liu, Ngoc Luu, Andrew D. Stephens, Benjamin H. Singer, Mark Yarmarkovich, Ying Ma, Weiqiang Chen, Katsuo Kurabayashi

**Affiliations:** Department of Mechanical and Aerospace Engineering, New York University, Brooklyn, NY 11201, USA; Department of Biomedical Engineering, New York University, Brooklyn, NY 11201, USA; Center for Computational Molecular Biology, Brown University, Providence, RI 02903, USA; Department of Pathology, New York University Grossman School of Medicine, New York, NY 10016, USA; Department of Biomedical Engineering, Columbia University, New York, NY 10027, USA; Department of Internal Medicine, Division of Pulmonary and Critical Care Medicine, University of Michigan Health System, Ann Arbor, MI, 48109, USA; Perlmutter Cancer Center, New York University Grossman School of Medicine, New York, NY, USA; Department of Biostatistics, Brown University, Providence, RI 02903, USA; School of Biomedical Engineering, Nanjing University, Suzhou, China 215163; Department of Chemical and Biomolecular Engineering, New York University, Brooklyn, NY 11201, USA

**Author notes:** Corresponding authors. Katsuo Kurabayashi Weiqiang Chen.

## Abstract

Cytotoxic immune cells coordinate their physical behaviors with dynamic molecular secretion to eliminate target cells. How secretion is organized across successive target encounters remains poorly understood because existing microscopy techniques cannot readily resolve both processes in the same moving cell. Here we present “digital molecular microscopy (dMM),” a live-cell-linked molecular imaging technique that integrates live-cell imaging, AI-assisted cell tracking, ultrasensitive multiplex molecular footprinting and physics-guided reconstruction to infer secretion dynamics without individual-cell compartmentalization. By tracking CD19 CAR-T cell-tumor interactions across hundreds of cells per experimental condition, dMM links migration, target engagement, killing outcomes and phenotypic states with multiplex secretion dynamics at single-cell resolution. We identify a highly migratory, polyfunctional CD8⁺ CAR-T cell subpopulation enriched for serial-killing activity. Behavior-resolved secretion profiling further reveals two distinct granzyme B (GzmB) secretion archetypes: pulsatile and sustained, with markedly different associations with killing competence. Among cells with high GzmB abundance, pulsatile secretors exhibit a 2.2-fold higher serial-killer fraction than sustained secretors. Effective serial killers repeatedly deploy engagement-associated molecular bursts while limiting secretion between successive target encounters, a pattern we term secretion discipline. Exhaustion disrupts behavior-secretion coupling at multiple stages, whereas therapeutic rest selectively restores distinct components of this coordination. By integrating live cellular behaviors with their molecular secretion histories, dMM establishes a broadly applicable microscopy framework for discovering previously unrecognized functional cell populations and uncovering the spatiotemporal organization of single-cell function.

## Main

Directly linking cellular behavior, molecular secretion and functional outcome at single-cell resolution remains a longstanding challenge^1^. This challenge is particularly important for cytotoxic immune-cell killing, in which a lymphocyte must search for targets, establish antigen-dependent engagement, release cytotoxic and inflammatory molecules, execute killing, detach and, in some cases, repeat this process across multiple targets^2,3^. Resolving how these behaviors are coordinated with molecular secretion is also important for engineering immune-cell therapies. Chimeric antigen receptor T (CAR-T) cells can induce durable remission in hematological malignancies^4,5^, yet functional heterogeneity, exhaustion and relapse remain major barriers to durable response^6–8^. A central question is how CAR-T cell killing competence relates to the amount of effector molecules released and to the timing and location of their release during successive target encounters.

CAR-T cells provide a clinically important and experimentally tractable model for dissecting this question. Individual CAR-T cells vary widely in their ability to migrate, engage tumor cells, kill, detach and kill again^9–11^. Recent studies have linked migratory and serial-killing behaviors with improved tumor control, tissue infiltration and clinical response, suggesting that rare high-potency cells may disproportionately influence therapeutic outcome^12,13^. Yet existing assays capture only fragments of this killing process. Conventional live-cell imaging can resolve migration, target engagement, killing and detachment, but not the secreted molecular signals accompanying these events^9–11^. By contrast, single-cell molecular assays, including flow cytometry, transcriptomic profiling and secretion assays, can quantify phenotype, gene expression or endpoint protein release, but generally lose the live history of cell movement, target engagement and killing outcome^14,15^. Even multidimensional endpoint profiling^13,16^ cannot resolve how secretion unfolds during individual live target engagements and killing events.

Recent secretion-imaging technologies have begun to narrow this gap by enabling ultrasensitive digital secretion measurements^17–20^, endpoint spatial secretion maps^21^, confined-cell real-time secretion monitoring^22,23^ or live-cell secretion imaging with fluorescent detection antibodies^24,25^. These advances establish important routes toward dynamic single-cell secretomics, but still involve trade-offs among sensitivity, multiplexing, cell confinement, perturbation and compatibility with standard live-cell imaging. Physical compartmentalization^26–28^, commonly used to facilitate single-cell secretion measurements, restricts cellular migration and dynamic interactions with neighboring cells. Current methods remain limited in their ability to link, within the same moving and interacting cell, the sequence of live behavior, the spatial distribution of secreted proteins and the timing of molecular release. As a result, it remains difficult to determine whether cells with comparable molecular output differ in how secretion is coordinated with target engagement and killing.

Here we introduce digital molecular microscopy (dMM), a live-cell-linked molecular imaging method that connects cellular behavior, phenotype, secretion and functional outcome in the same individual cell (Fig. 1a). dMM combines minimally perturbed live-cell imaging and immunophenotyping with endpoint multiplex molecular footprinting and trajectory-guided computational analysis. During live culture, dMM images immune cells as they migrate, interact with and kill target cells, while capturing secreted proteins on an underlying molecular sensing surface without compartmentalization. These secretion footprints are subsequently detected by ultrasensitive endpoint multiplex single-molecule amplification. Recorded cell trajectories are then integrated with molecular footprints to quantify behavior-associated secretion abundance and, through physics-constrained reconstruction, infer time-resolved secretion dynamics for individual cells. In this way, dMM links multiple secretion events to the behavior of moving single cells and transforms secretion from an accumulated endpoint measurement into a dynamic same-cell physiological variable.

**Fig. 1.**
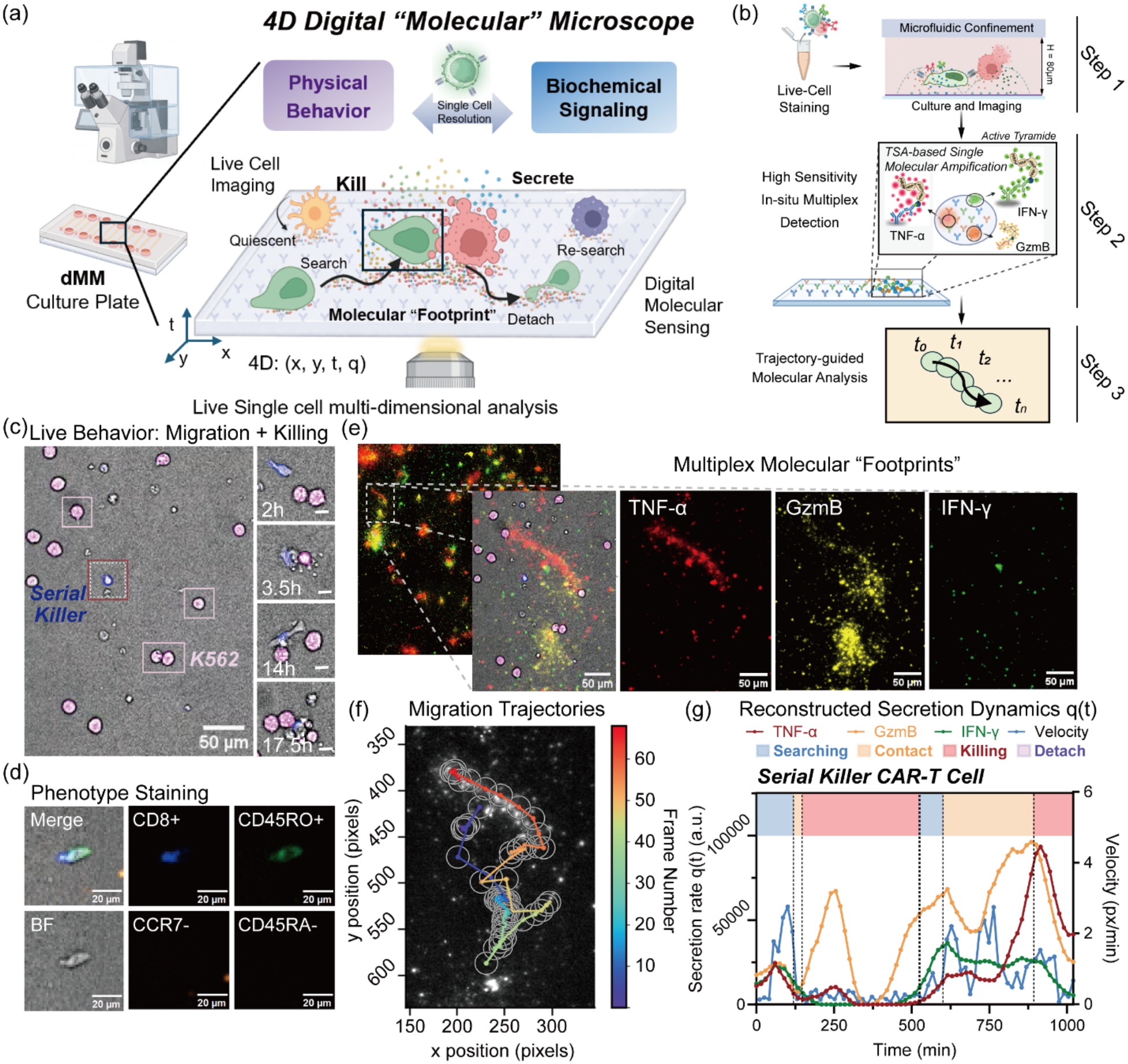
Digital molecular microscopy (dMM) links live-cell behavior to molecular secretion dynamics. **a**, Conceptual overview of dMM for connecting live-cell physical behavior with molecular secretion at single-cell resolution. Dynamic cellular behaviors, including migration, target engagement, killing, detachment and re-search, are linked to molecular secretion and functional outcome in individual moving cells. **b**, dMM workflow combining minimally perturbed live-cell staining and imaging, high-sensitivity endpoint multiplex molecular footprinting and trajectory-guided computational analysis. **c**, Representative live-cell imaging sequence of a CD19 CAR-T cell undergoing serial tumor-cell killing. **d**, Phenotype staining of the same CAR-T cell, identifying a CD8⁺CD45RO⁺CCR7⁻CD45RA⁻ effector-memory-like phenotype. **e**, Endpoint three-plex molecular footprint images showing spatial secretion patterns of GzmB, TNF-α and IFN-γ in the same field of view. **f**, Spatial registration of the recorded CAR-T cell trajectory with its corresponding molecular footprint, enabling trajectory-informed linkage between cellular behavior and secreted molecular signal. **g**, Physics-constrained reconstruction of single-cell secretion dynamics, q(t), aligned with migration velocity and annotated cellular behaviors during serial killing.

Using dMM, we discover how CAR-T cells coordinate molecular secretion during serial killing. dMM identifies a highly migratory, polyfunctional CD8⁺ CAR-T cell population enriched for serial-killing activity and reveals two functionally distinct granzyme B (GzmB) secretion archetypes: pulsatile and sustained secretion. Effective serial killers preferentially deploy engagement-associated molecular bursts while limiting secretion between successive target encounters, a pattern we term secretion discipline. We further show that killing competence is associated with both molecular output and behavioral activity, which are differentially impaired during exhaustion and partially restored during recovery. These findings highlight the temporal and spatial organization of molecular secretion as an important dimension of cytotoxic immune-cell function.

## Results

### dMM links live-cell behavior to molecular secretion

The dMM workflow comprises three integrated layers: live-cell behavior, endpoint molecular footprinting and trajectory-guided molecular analysis (Fig. 1b). The live-cell layer records immune-cell migration, target engagement, killing, detachment and re-search during minimally perturbed culture in a microfluidic imaging device. The molecular layer captures secreted proteins on the underlying sensing surface and detects them after live imaging using high-sensitivity endpoint multiplex digital molecular imaging. The computational layer then spatially aligns each cell trajectory with the corresponding endpoint molecular footprint to quantify behavior-associated secretion abundance and reconstruct time-resolved secretion dynamics from the same individual cell. In this way, dMM links live behavior and high-sensitivity molecular detection through the same-cell trajectory, allowing secretion to be interpreted in the context of cellular history.

To demonstrate the capabilities of dMM, we applied it to CD19 CAR-T cells interacting with antigen-positive K562 tumor cells. A representative CD8⁺ CAR-T cell migrated across the dMM surface and sequentially killed four tumor cells, demonstrating the ability of live imaging to resolve serial-killing behavior in space and time (Fig. 1c). Phenotype staining of the same cell identified it as a CD8⁺CD45RO⁺CCR7⁻CD45RA⁻ effector-memory-like CAR-T cell (Fig. 1d). Endpoint three-plex molecular footprinting of the same field then revealed spatial secretion patterns of GzmB, TNF-α and IFN-γ associated with the recorded trajectory (Fig. 1e,f). Physics-constrained reconstruction of these molecular footprints yielded time-resolved secretion profiles, q(t), that were aligned with migration, tumor engagement and killing events (Fig. 1g). Thus, dMM transforms live-cell imaging from a primarily behavioral readout into a multidimensional functional measurement that integrates phenotype, cellular behavior, molecular secretion dynamics and functional outcome from the same moving single cell.

### Multiplex footprints capture single-cell secretion

To support live-cell-linked molecular imaging, we next developed the molecular footprinting layer of dMM. This assay was designed to preserve secreted proteins on the sensing surface during cell culture and subsequently detect them through high-sensitivity single-molecule amplification. We developed a sequential tyramide signal amplification (TSA)-based digital immunoassay, in which capture antibodies were immobilized on the dMM surface, secreted proteins were captured locally, and individual molecular species were detected through iterative antibody labeling, enzymatic amplification, quenching and blocking of residual biotin-binding sites (Extended Data Fig. 1a). This sequential strategy enabled multiplex detection on the same surface while maintaining compatibility with live-cell culture and endpoint imaging in the dMM microfluidic device (Extended Data Fig. 1b).

We characterized the analytical performance of the multiplex digital molecular footprinting assay. Recombinant protein calibration experiments produced spatially resolved, digitally countable TSA-amplified molecular signals (Extended Data Fig. 1c). Across GzmB, TNF-α and IFN-γ, the assay achieved detection limits ranging from 0.23 to 9.65 pg/mL, outperforming corresponding commercial ELISAs despite the limited sample volume (<5 µL) and short incubation time (30 min) in the microfluidic chamber (Extended Data Fig. 1d). These volume- and time-constrained assay conditions were intentionally designed to facilitate the detection of dynamic single-cell secretion while preserving the spatial localization of molecular footprints. Cross-reactivity testing further showed minimal signal bleed-through among the selected antibody pairs (Extended Data Fig. 1e). To enable sequential multiplexing, we optimized the enzyme quenching and surface blocking conditions to suppress residual enzyme activity and labeling from preceding detection cycles while preserving antigen detection in subsequent amplification cycles (Extended Data Fig. 1f–h).

We then tested whether the molecular footprinting assay could capture biologically regulated CAR-T secretion at single-cell resolution. As a controlled activation model, CAR-T cells were stimulated on biomimetic surfaces presenting CD19 antigen alone or CD19 together with intercellular adhesion molecule 1 (ICAM-1) to model adhesion-supported target engagement (Extended Data Fig. 2a). Inclusion of ICAM-1 significantly enhanced CAR-T molecular secretion across all three markers compared with CD19 alone, consistent with adhesion-supported CAR activation (Extended Data Fig. 2b). Time-course experiments further revealed the progressive accumulation of single-cell molecular footprints during the first four hours of activation (Extended Data Fig. 2c).

Multiplex footprinting also showed substantial single-cell secretion heterogeneity. Across two CAR-T populations representing different donors and CAR constructs, individual cells displayed diverse combinations of GzmB, TNF-α and IFN-γ secretion, defining cytotoxic-like, communication-like and polyfunctional-like molecular states (Extended Data Fig. 2d). Gaussian mixture modeling (GMM) of single-cell secretion profiles further revealed distinct molecular clusters based on cytotoxic and communication-associated secretion signatures (Extended Data Fig. 2e). Integration with CD4/CD8 phenotype information revealed distinct phenotypic compositions among the secretion-defined populations: cytotoxic-like secretors were predominantly CD8⁺ (93.2%), whereas communication-like secretors were enriched for CD4⁺ cells (68.9%) (Extended Data Fig. 2f). Together, these results establish multiplex molecular footprinting as a sensitive and biologically informative readout of single-cell secretion, providing the molecular foundation for subsequent integration with live-cell behavior and reconstruction of secretion dynamics.

### Trajectory-guided quantification and reconstruction of secretion dynamics

Endpoint molecular footprints preserve the spatial distribution of captured proteins, but by themselves do not reveal when secretion occurred or how it was associated with cellular behavior. To extract this information, we developed an integrated computational framework that combines recorded cell trajectories and behavioral histories with endpoint molecular footprints (Fig. 2a). An AI-assisted cell identification and tracking pipeline uses a trained cell segmentation model to identify CAR-T cells and target cells, followed by an adapted video segmentation model to track individual cells throughout live imaging (see Methods). The extracted cell trajectories are then spatially aligned with endpoint multiplex molecular images. Validation against manual annotations revealed median centroid localization errors below the mean cell diameter, although the mean and variability of tracking errors increased over time (Extended Data Fig. 3a–e). An additional interframe displacement-based trajectory screening filter (50 pixels) was selected to reduce tracking error variability while retaining 83.9% of the evaluated cells (219 of 261). Tracking performance was further evaluated across independent live-cell datasets and functional behavior groups (Extended Data Fig. 3f–h). Two complementary analytical approaches were then applied to the spatially aligned trajectories and molecular footprints: trajectory- and behavior-guided molecular footprint segmentation for quantifying secretion abundance, and physics-constrained kernel convolution (pcKC) for reconstructing time-resolved secretion dynamics.

**Fig. 2.**
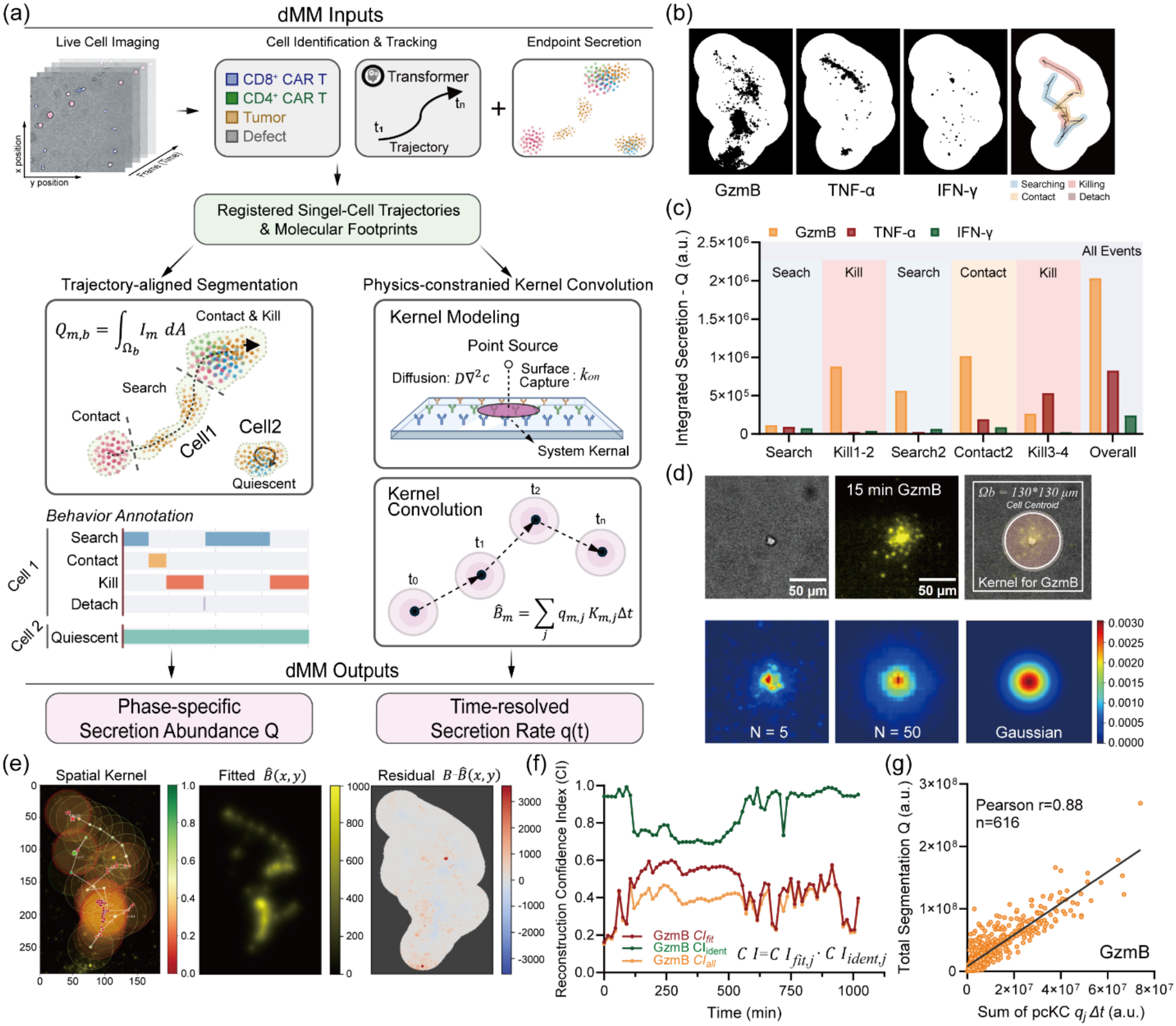
Trajectory-guided secretion quantification and reconstruction of secretion dynamics. **a**, Integrated dMM computational pipeline for single-cell molecular quantification and secretion dynamics reconstruction. Live-cell image sequences are processed by AI-assisted cell identification and trajectory tracking and registered with endpoint multiplex molecular footprints. Two complementary analytical approaches are applied to the registered data: trajectory- and behavior-guided footprint segmentation for quantifying phase-specific secretion abundance (Q) and physics-constrained kernel convolution (pcKC) for reconstructing time-resolved secretion rates (q(t)). **b**, Segmented molecular footprint masks for GzmB, TNF-α and IFN-γ obtained by intensity thresholding, together with the spatial trajectory color-coded by cellular behavior, for the representative serial-killing CAR-T cell shown in Fig. 1. **c**, Integrated molecular abundance (Q) associated with individual behavioral intervals and the entire cell trajectory, quantified by trajectory- and behavior-guided molecular footprint segmentation. **d**, Empirical measurement of the GzmB molecular capture kernel from minimally moving single cells over a 15-min secretion interval. Averaging across increasing numbers of cells (n = 5 and 50) yields a progressively smoother capture profile, which is fitted with a two-dimensional Gaussian function for pcKC modeling. **e**, Reconstruction of the GzmB molecular footprint for the representative serial-killing cell shown in Fig. 1. Spatial capture kernels and their overlap along the recorded cell trajectory are visualized, together with the reconstructed molecular footprint (B̂) and residual map (B − B̂). **f**, Reconstruction confidence index (CI) for GzmB secretion dynamics, combining local model-fit quality (*CI_fit_*) with trajectory-based spatial identifiability (*CI_ident_*_)_ to estimate reconstruction reliability over time. **g**, Correlation between the temporally integrated pcKC-reconstructed GzmB secretion rates (Σⱼ qⱼ Δt) and total secretion abundance (Q) quantified by trajectory-guided molecular footprint segmentation across 616 CAR-T cells (Pearson’s r = 0.88).

To quantify single-cell secretion abundance, we segmented molecular footprints within spatial regions defined by individual cell trajectories. Following background subtraction and intensity thresholding, the integrated pixel intensity within the trajectory-covered region was used to quantify total secretion abundance (Q). By incorporating behavioral annotations, this approach further enabled quantification of molecular abundance associated with individual behavioral intervals along the cell trajectory (see Methods). For the representative serial-killing CAR-T cell shown in Fig. 1, trajectory-guided segmentation identified molecular footprints of GzmB, TNF-α and IFN-γ associated with sequential searching, contact and killing intervals (Fig. 2b). Integration of the corresponding molecular signals revealed distinct patterns of secretion abundance across behavioral intervals and molecular markers (Fig. 2c). Although this approach provides a quantitative measure of total secretion abundance, attribution of molecular signals to individual behavioral intervals becomes ambiguous when different trajectory segments spatially overlap.

To infer how molecular secretion evolved as individual cells migrated and interacted with targets, we developed the pcKC algorithm, in which each tracked cell is represented as a moving point source. Under diffusion-dominated transport and non-saturating surface capture conditions, secretion during a short time interval generates a spatial molecular response around the cell’s location that can be described by a marker-specific capture kernel. As the cell migrates, these spatial responses accumulate on the capture surface to generate the endpoint molecular footprint. By discretizing the recorded trajectory into short time intervals, the endpoint footprint can be modeled as a linear superposition of spatially shifted capture kernels weighted by the amount of secretion in each interval. Secretion dynamics, q(t), are then inferred by solving a non-negative inverse problem with temporal smoothness regularization, converting the static endpoint footprint into a reconstructed secretion-rate history for each tracked cell (Fig. 2a, see Methods).

To experimentally define the molecular capture kernel, we measured 15-min secretion footprints from minimally moving single CAR-T cells. Using GzmB as a representative marker, individual footprints exhibited local spatial heterogeneity, whereas averaging across increasing numbers of cells yielded a smoother, approximately two-dimensional Gaussian profile (Fig. 2d). Similar empirical capture kernels were obtained for TNF-α and IFN-γ (Extended Data Fig. 4a). Across all three markers, kernel width showed little dependence on total integrated molecular intensity (Extended Data Fig. 4b), supporting the approximation of a secretion-amplitude-independent kernel shape. These observations allowed us to represent each marker-specific molecular capture response using a unit-normalized Gaussian kernel for pcKC reconstruction.

We next evaluated how well pcKC could reconstruct molecular secretion from moving cells. Using the inferred secretion history and recorded cell trajectory, we regenerated the endpoint molecular footprint and compared it with the experimentally measured image. For the representative serial-killing CAR-T cell shown in Fig. 1, the reconstructed molecular footprint reproduced the locations and spatial extent of the major GzmB secretion regions (Fig. 2e), with similar results obtained for TNF-α and IFN-γ (Extended Data Fig. 4c). However, different secretion events occurring at nearby or repeatedly visited locations may generate spatially overlapping molecular footprints, making their individual contributions difficult to distinguish in time. We therefore defined a reconstruction confidence index (*CI*) that integrates two complementary measures: local model-fit quality (*CI_fit_*), which evaluates how well the reconstructed footprint matches the measured molecular signal, and spatial identifiability (*CI_ident_*), which evaluates how distinguishable the molecular responses associated with individual time points are from those of the remaining cell trajectory (Fig. 2f). Across the three molecular markers, empirical and Gaussian-fitted capture kernels yielded comparable confidence profiles, with Gaussian-fitted kernels providing slightly higher overall reconstruction confidence in the representative cell (Extended Data Fig. 4d–f). We therefore adopted Gaussian-fitted capture kernels for subsequent analyses.

We further examined the sensitivity of pcKC reconstruction to regularization strength and molecular capture kernel size. Regularization analysis revealed the expected trade-off between resolving temporal variations and suppressing reconstruction noise: weak regularization produced irregular spikes, whereas excessive regularization obscured distinct temporal secretion features (Extended Data Fig. 4g). We selected an intermediate regularization parameter (α = 0.01) to balance these effects. In contrast, isotropic variation of Gaussian kernel width from 0.7σ to 1.3σ, with each perturbed kernel renormalized to unit integral, produced only minor changes in the reconstructed secretion profiles across all three molecular markers (Extended Data Fig. 4h).

Finally, to evaluate quantitative consistency between the two complementary analytical approaches, we compared total secretion abundance obtained by trajectory-guided molecular footprint segmentation with temporally integrated secretion rates reconstructed by pcKC. Across 616 tested CAR-T cells, the two approaches showed good correlations for GzmB (Pearson’s r = 0.88; Fig. 2g), TNF-α (r = 0.77) and IFN-γ (r = 0.84; Extended Data Fig. 4i,j). These results establish a complementary computational framework for quantifying single-cell molecular abundance and reconstructing secretion dynamics in the context of live cellular behavior, enabling subsequent multidimensional functional analysis of moving and interacting CAR-T cells.

### Behavior-secretion maps identify CD8^+^ serial-killers

Having established the dMM technology and the computational framework, we next asked whether integrated behavior-secretion measurements could identify CAR-T cells with superior serial-killing potency. Here we classified individual CAR-T cells according to their live-cell interaction history and killing outcome, defining four functional groups: serial killers, which killed two or more tumor cells; one-killers, which killed one tumor cell; contact-only cells, which engaged targets without observed killing; and non-contact cells, which did not engage any targets during the approximately 20-h live-cell imaging window (Fig. 3a). This outcome-driven classification allowed dMM-derived phenotype, migration and secretion features to be compared across functional groups.

**Fig. 3.**
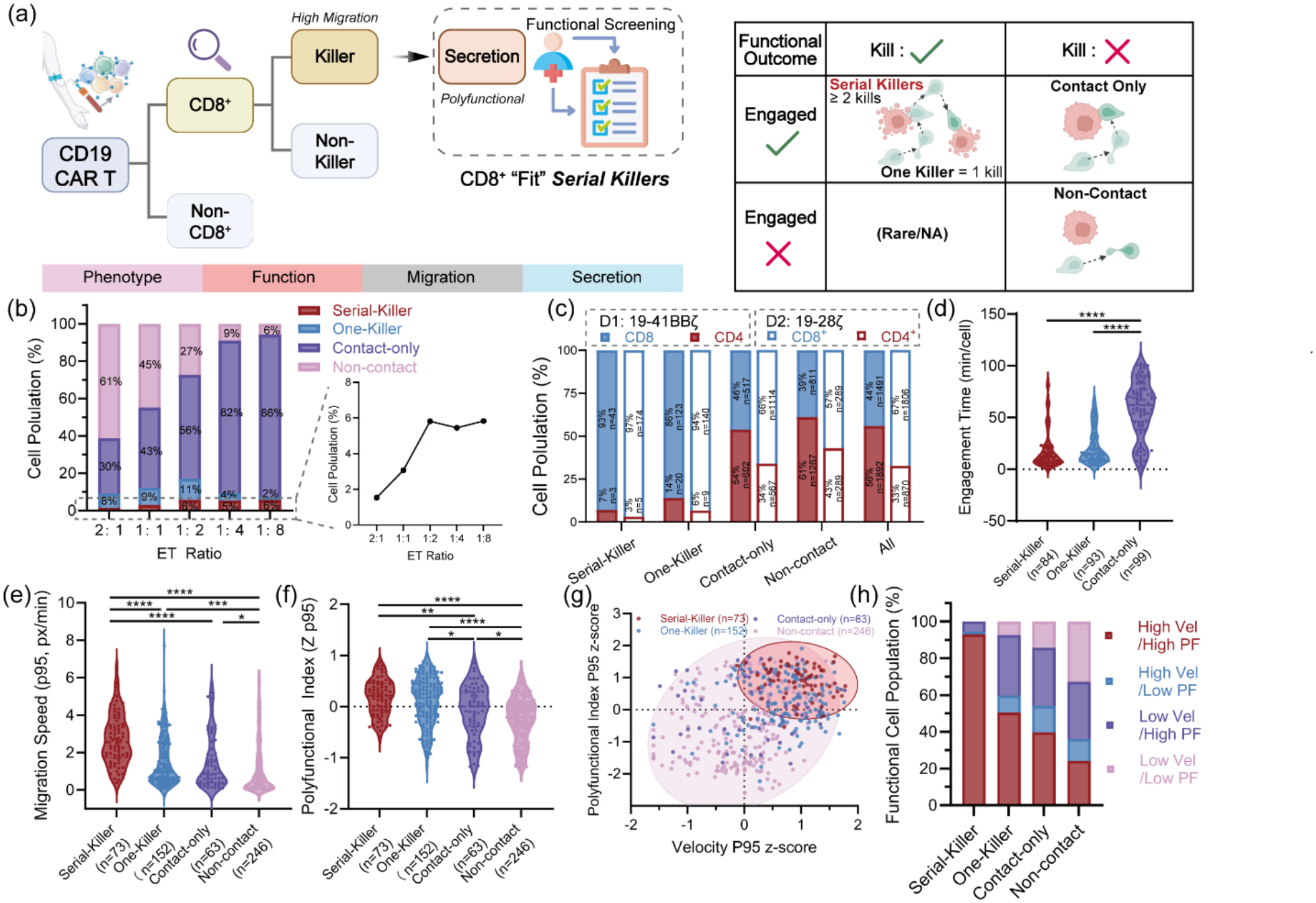
dMM identifies CD8⁺ serial killers by integrated migration and polyfunctional secretion. **a**, dMM functional screening strategy integrating phenotype, live-cell behavior, migration, target-engagement outcome and multiplex molecular secretion. CAR-T cells were classified by observed killing outcomes and target engagement as serial killers, one-killers, contact-only cells or non-contact cells. **b**, Functional-class composition across effector-to-target (E:T) ratios, with the inset showing the serial-killer fraction as a function of target availability. **c**, CD4⁺ and CD8⁺ composition across functional groups in two CAR-T cell populations representing different donors and CAR constructs (4-1BBζ and CD28ζ), showing consistent enrichment of CD8⁺ cells among serial killers. **d**, Mean target-engagement duration per cell across serial killers, one-killers and contact-only cells. Individual engagement durations include both contact and killing intervals, where applicable, associated with the same target cell. **e**, Single-cell migration velocity quantified by the 95th percentile (p95) of velocity along individual cell trajectories (n = 534 cells). **f**, Polyfunctional secretion index (PFI) across functional groups, calculated as the cell-level p95 of the combined standardized GzmB, TNF-α and IFN-γ molecular intensities sampled along individual cell trajectories (n = 534 cells). **g**, Two-dimensional behavior–secretion map integrating standardized p95 migration velocity and polyfunctional secretion scores for serial killers (n = 73), one-killers (n = 152), contact-only cells (n = 63) and non-contact cells (n = 246). Quadrants are defined by zero on both standardized axes. **h**, Distribution of each functional group across the four migration-polyfunction quadrants (High Velocity/High Polyfunctional-Index; High Velocity/Low Polyfunctional-Index; Low Velocity/High Polyfunctional-Index; and Low Velocity/Low Polyfunctional Index).

We first examined whether increasing target availability was sufficient to promote serial killing. Across a series of effector-to-target (E:T) ratios, increasing tumor-cell abundance progressively reduced the fraction of non-contact cells and increased the fraction of contact-only cells. In contrast, the serial-killer fraction increased up to an E:T ratio of approximately 1:2 and remained relatively stable with further increases in target density (Fig. 3b). These observations suggest that although target availability influences encounter probability, it alone is insufficient to determine serial-killing competence.

Serial-killing behavior was strongly enriched among CD8⁺ CAR-T cells. Across two CAR-T populations representing different donors and CAR constructs (4-1BBζ and CD28ζ), CD8⁺ cells accounted for 93% and 97% of serial killers, respectively, compared with 44% and 67% of the overall populations (Fig. 3c). This enrichment suggests that CD8 phenotype is associated with serial-killing competence but is insufficient to fully define function, as many CD8⁺ cells did not become serial killers. We next examined whether serial killers differed in their dynamic behavior. Both serial killers and one-killers exhibited significantly shorter mean target-engagement durations than contact-only cells (P < 0.0001 for both comparisons; Fig. 3d). Migration is an important component of target searching, but target engagement can slow or immobilize CAR-T cells during tumor interactions, such that mean migration speed can underestimate their migratory capacity. We therefore quantified the 95th percentile (p95) of migration velocity for each cell as a measure of high-end migratory capacity during live-cell imaging. Serial killers exhibited significantly higher p95 migration velocities than the other three functional groups (P < 0.0001 for all three comparisons; Fig. 3e), indicating that they maintained high migratory capacity while undergoing repeated target engagement and killing.

To characterize combined cytotoxic and communication-associated molecular output, we calculated a polyfunctional secretion index (PFI) by averaging the marker-specific z-scores of log-transformed molecular intensities of GzmB, TNF-α and IFN-γ sampled along each cell trajectory and extracting the 95th percentile of the resulting index for each cell (see Methods). Serial killers showed higher polyfunctional secretion scores than non-engaged (*P*<0.0001) and engagement-only cells (*P*<0.01), whereas their scores were not significantly different from one-killers (Fig. 3f). These results suggest that polyfunctional secretion is associated with productive killing, though may not fully differentiate between serial-killers and one-killers. We therefore combined standardized migration and polyfunctional secretion scores into a two-dimensional behavior–secretion map of 534 CAR-T cells (Fig. 3g). Four functional quadrants were defined relative to the population mean of each standardized feature. More than 90% of serial killers occupied the high-migration, high-polyfunction quadrant, whereas one-killers and contact-only cells exhibited more heterogeneous functional distributions and non-contact cells were enriched in the low-migration, low-polyfunction quadrant (Fig. 3h). Thus, dMM identified a CD8-enriched serial-killing population characterized by a combination of high migratory capacity and high polyfunctional molecular output, rather than by phenotype or molecular secretion alone.

As complementary molecular evidence for these dMM-defined functional characteristics, we performed single-cell RNA sequencing of non-activated and K562-activated CAR-T cells (see Methods). Transcriptomic analysis identified 13 transcriptional clusters, including four CD8⁺ clusters with distinct cytotoxic, activation, migration/trafficking and exhaustion-associated gene programs (Extended Data Fig. 5a,b,e). Sample-specific hashtag labeling revealed a marked expansion of the killer-like CD8⁺ transcriptional subpopulation following antigen activation (Extended Data Fig. 5c,d). This subpopulation exhibited significantly higher cytotoxicity, polyfunctionality and migration-associated gene signature scores, together with a lower exhaustion-associated signature score (Extended Data Fig. 5f). Although these transcriptomic measurements were not paired with individual dMM-imaged cells, they provide complementary evidence for activated CD8⁺ effector programs consistent with the migratory and polyfunctional characteristics enriched among serial killers.

### Behavior-resolved secretion reveals functionally distinct CAR-T secretion archetypes

Having identified highly migratory and polyfunctional CD8⁺ CAR-T cells enriched for serial killing, we next examined how these cells temporally coordinate molecular secretion throughout the dynamic serial-killing loop, in which a CAR-T cell repeatedly searches for targets, engages and kills them, detaches and resumes searching (Fig. 4a). dMM revealed strikingly different temporal patterns of cytotoxic secretion among individual CAR-T cells. A representative CD8⁺ serial killer exhibited localized molecular bursts during successive target engagements, with reduced secretion as the cell resumed searching for new targets. In contrast, another CAR-T cell deposited substantial GzmB along its migration trajectory before target encounter, despite exhibiting poor killing function (Fig. 4b). Reconstruction of their molecular secretion dynamics revealed two contrasting GzmB secretion patterns: recurrent, engagement-associated pulses in the serial killer and relatively sustained GzmB secretion extending across searching and engagement intervals in the GzmB-leaky cell (Fig. 4c). These observations suggest that effective serial killing may involve not only the ability to initiate cytotoxic secretion upon target engagement, but also the ability to suppress secretion between successive encounters, a functional characteristic we refer to as secretion discipline. Additional single-cell molecular footprints illustrated these contrasting secretion patterns (Extended Data Fig. 6a,b).

**Fig. 4.**
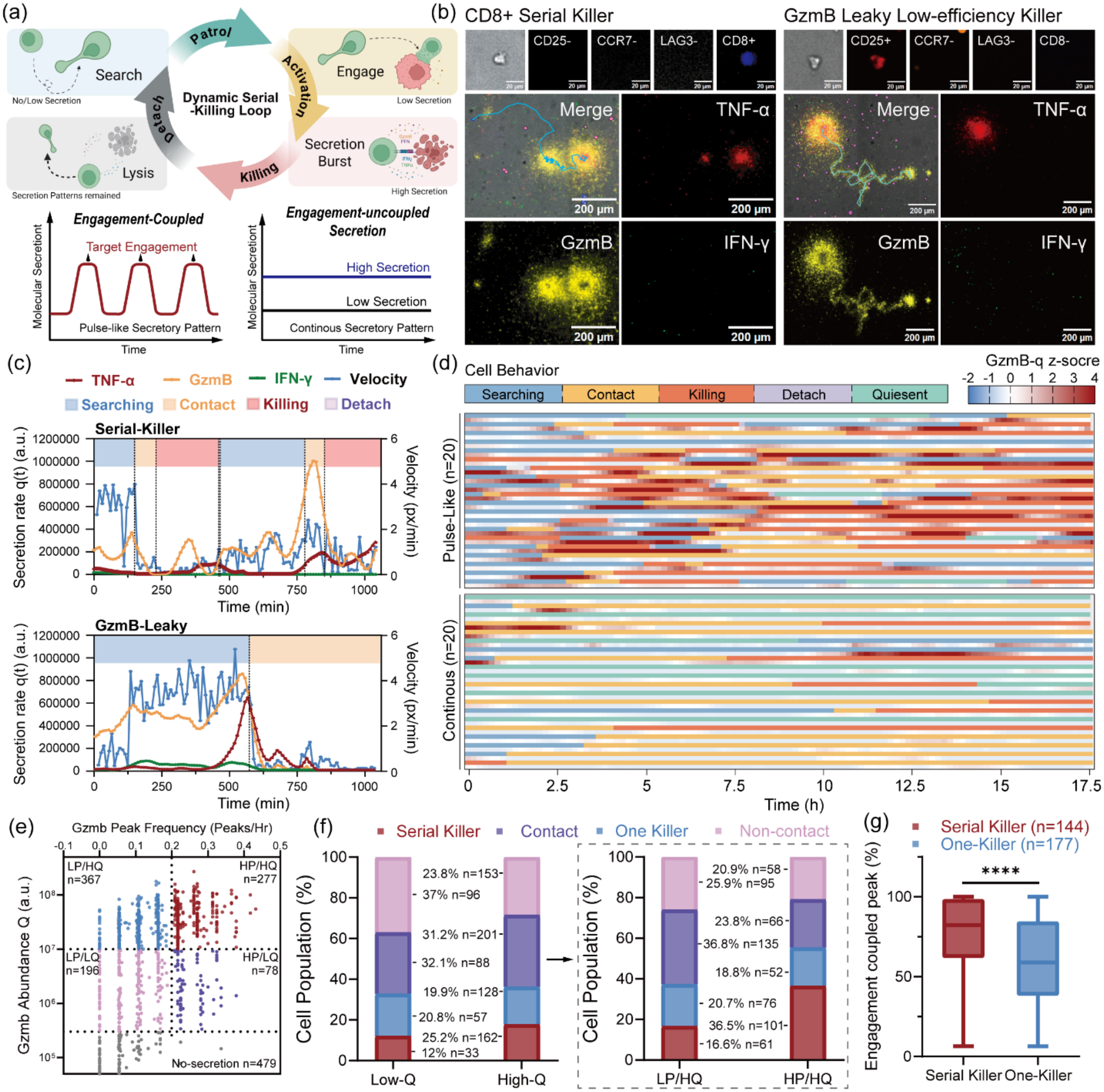
Distinct GzmB secretion archetypes reveal temporal secretion discipline during CAR-T serial killing. **a**, Schematic of the dynamic CAR-T serial-killing loop, linking target search, engagement, molecular secretion, killing, detachment and re-search, together with conceptual illustrations of distinct temporal secretion patterns. **b**, Representative CD8⁺ serial killer exhibiting localized molecular secretion associated with successive target engagements (left) and GzmB-leaky CAR-T cell exhibiting substantial GzmB secretion along its migration trajectory before target engagement (right). Immunophenotyping, recorded cell trajectories and endpoint multiplex molecular footprints of GzmB, TNF-α and IFN-γ are shown for both cells. **c**, Reconstructed molecular secretion dynamics, q(t), and migration velocity of the representative serial killer and GzmB-leaky cell, aligned with annotated cellular behaviors. **d**, Behavior-annotated heatmaps of reconstructed GzmB secretion rates, q(t) for the same individual CAR-T cells, illustrating distinct pulsatile and sustained secretion archetypes (n = 20 cells per archetype). Molecular signals are displayed as z-scores. **e**, Single-cell map of total GzmB secretion abundance (Q) versus reconstructed GzmB secretion peak frequency. Cells were classified according to secretion abundance and peak frequency, with a peak-frequency threshold of 0.2 peaks h⁻¹ distinguishing high-pulsatility (HP) and low-pulsatility (LP) populations. HQ and LQ denote high and low secretion abundance, respectively. Cells below the secretion-detection threshold are shown separately. **f**, Functional-class composition of low-GzmB-abundance (n = 274) and high-GzmB-abundance (n = 644) populations, excluding cells below the secretion-detection threshold (left). Functional-class composition of low-pulsatility (LP/HQ, n = 367) and high-pulsatility (HP/HQ, n = 277) secretors within the high-GzmB-abundance population (right). **g**, Percentage of detected molecular secretion peaks occurring during target-engagement intervals (contact and killing) in serial killers (n = 144) and one-killers (n = 177).

To further characterize these temporal secretion patterns, we visualized reconstructed GzmB secretion dynamics, q(t), alongside annotated cellular behaviors (Fig. 4d). The reconstructed secretion profiles revealed two distinct temporal secretion archetypes: pulsatile secretion, characterized by recurrent secretion peaks separated by periods of reduced molecular output, and sustained secretion, characterized by relatively persistent molecular output with fewer detected peaks. The corresponding trajectory-associated molecular intensity profiles, I(t), revealed substantial GzmB signals in both groups (Extended Data Fig. 6c), illustrating that cytotoxic molecular footprints can arise from different temporal secretion patterns. To examine whether this coordination between behavior and molecular secretion extended across the CAR-T population, we compared molecular abundance associated with non-engaged (quiescent and searching) and engaged (contact and killing) behavioral phases between serial killers and contact-only cells. Among resting and activated CAR-T cells exhibiting both behavioral phases, serial killers showed significant engagement-associated increases in molecular abundance across GzmB, TNF-α and IFN-γ (n = 144 cells), whereas contact-only cells exhibited a significant increase only in TNF-α (n = 234 cells; Extended Data Fig. 6d).

We next asked whether these distinct GzmB secretion archetypes were associated with CAR-T killing competence. We mapped individual cells according to total GzmB secretion abundance (Q) and reconstructed secretion peak frequency (Fig. 4e). As expected, cells with high GzmB abundance contained a greater fraction of serial killers than those with low abundance (25.2% versus 12.0%; Fig. 4f, left). However, high GzmB abundance alone did not define an effective killer. Within the high-GzmB population, classification by secretion peak frequency using a threshold of 0.2 peaks h⁻¹ (dashed line) further revealed two functionally distinct subpopulations. The pulsatile secretion population exhibited a 2.2-fold higher fraction of serial killers than the low-pulsatility population (36.5% versus 16.6%, n = 277 and 367 cells, respectively), accompanied by a reduction in the contact-only fraction from 36.8% to 23.8% (Fig. 4f, right). Thus, despite substantial cytotoxic molecular output, cells exhibiting relatively sustained GzmB secretion were more frequently associated with nonproductive target interactions, whereas pulsatile GzmB secretion was preferentially associated with serial killing.

We further examined whether pulsatile GzmB secretion was associated with the behavioral organization of multiplex molecular output. Within the high-GzmB population, pulsatile secretors exhibited higher reconstructed secretion rates during contact and killing across GzmB, TNF-α and IFN-γ, whereas secretion rates during searching were lower (Extended Data Fig. 6e). This suggests that the pulsatile GzmB secretion archetype is associated with broader engagement-dependent molecular activity. Furthermore, serial killers exhibited a significantly greater fraction of secretion peaks occurring during target engagement than one-killers (P < 0.0001; Fig. 4g). These findings suggest that efficient CAR-T serial killing is associated not simply with abundant cytotoxic secretion, but with disciplined temporal organization of molecular output, characterized by recurrent engagement-associated bursts and periods of reduced secretion between successive target encounters.

### Functional state transitions remodel the CAR-T serial-killing circuit

We next investigated how the coordination of CAR-T serial killing changes during antigen activation, chronic antigen exposure and functional recovery. We established an in vitro CAR-T state-transition model^29^ in which CAR-T cells were sampled following pre-conditioning (resting), short-term antigen stimulation (activated), repeated antigen challenge (exhausted) and subsequent therapeutic rest (recovered), and profiled using dMM (Fig. 5a, see Methods). Dasatinib was included as a recovery intervention because transient inhibition of CAR signaling has been shown to induce a reversible rest state and restore function in exhausted CAR-T cells through transcriptional and epigenetic remodeling^30,31^. Longitudinal changes in CAR-T differentiation, activation and exhaustion-associated markers, together with changes in cumulative molecular secretion, supported the establishment of these functional states (Extended Data Fig. 7). Activation increased the serial-killer fraction to 18%, whereas repeated antigen challenge resulted in a near-complete loss of serial killing, accompanied by an expansion of the non-contact population to 59%. Following therapeutic rest, the serial-killer fraction partially recovered to 10% (Fig. 5b). We therefore sought to understand how individual components of the serial-killing circuit were disrupted during exhaustion and subsequently restored during functional recovery.

**Fig. 5.**
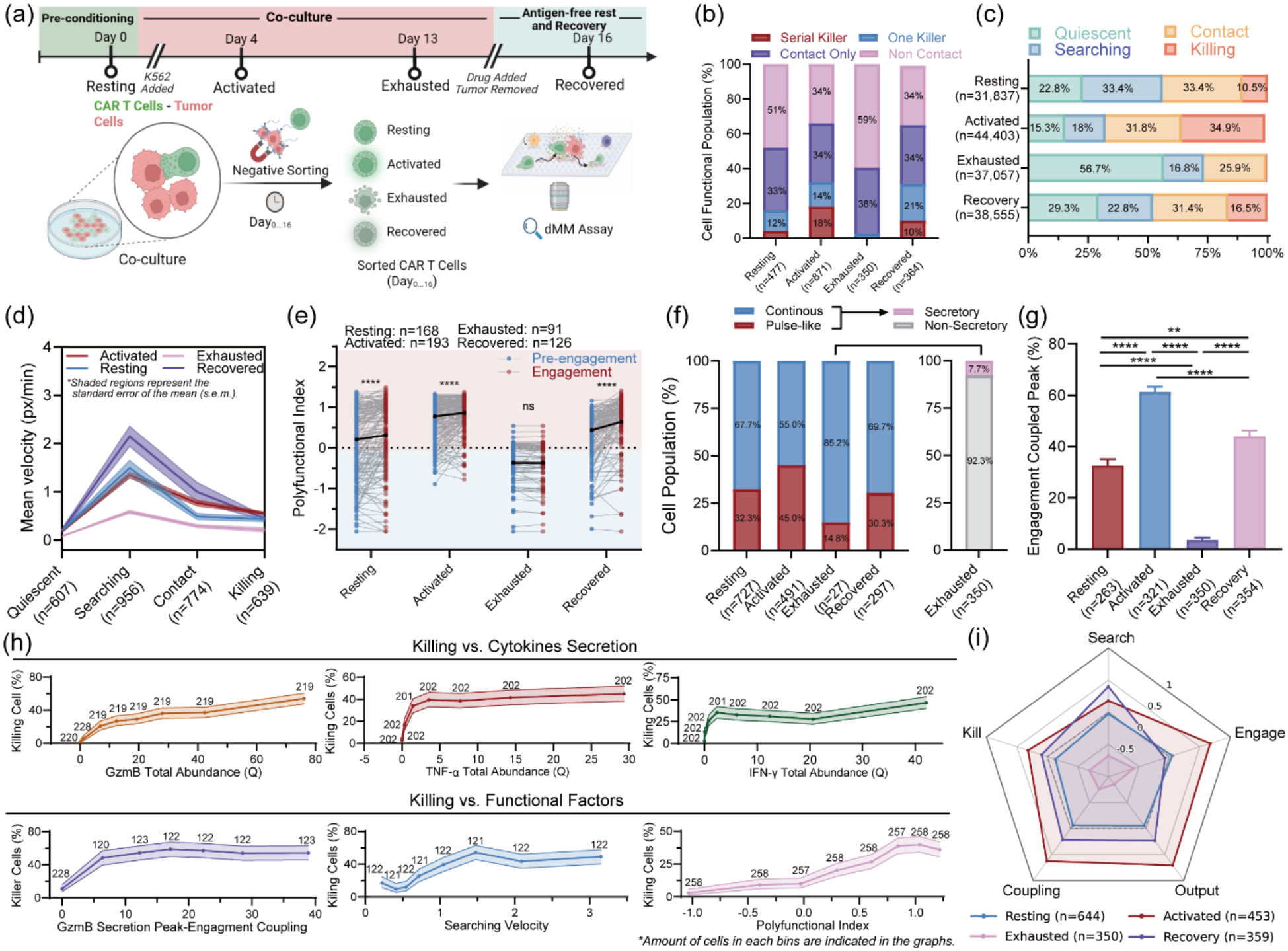
Functional state transitions generate, collapse and partially restore the CAR-T serial-killing circuit. **a**, In vitro CAR-T state-transition model for profiling resting, activated, exhausted and recovered CAR-T cells using dMM. CAR-T cells were isolated following pre-conditioning, short-term antigen stimulation, repeated antigen challenge and subsequent therapeutic rest. Recovery populations include cells subjected to dasatinib treatment or cytokine-supported rest with IL-2 or IL-7/IL-15. **b**, Functional-class composition across CAR-T states, showing the fractions of serial killers, one-killers, contact-only cells and non-contact cells. **c**, Distribution of observed cellular behavior across functional states, including quiescent, searching, contact and killing phases. **d**, Mean migration velocity during individual behavioral phases across the four CAR-T functional states. **e**, Paired comparison of polyfunctional secretion indices between non-engaged (quiescent and searching) and engaged (contact and killing) phases in resting (n = 168), activated (n = 193), exhausted (n = 91) and recovered (n = 126) CAR-T cells. Only cells exhibiting both behavioral phases were included. **f**, Relative proportions of pulsatile and sustained GzmB secretors among secretion-positive CAR-T cells across functional states, classified using the secretion abundance and peak-frequency thresholds established in Fig. 4e. The right panel shows the fractions of secretion-positive and below-threshold cells within the exhausted population (n = 350). **g**, Percentage of detected molecular secretion peaks occurring during target-engagement intervals across resting, activated, exhausted and recovered CAR-T cells. **h**, Relationships between killing competence and individual molecular and behavioral characteristics across pooled CAR-T functional states. The fraction of productive killers (serial killers and one-killers) was evaluated across ranges of total molecular abundance (Q) for GzmB, TNF-α and IFN-γ, GzmB secretion–engagement coupling, search-phase migration velocity and PFI. Numbers above data points indicate the number of cells in each bin. **i**, Standardized functional profiles across cell states. The radar plot summarizes five functional metrics for each CAR T-cell state. Search: the migration speed of the CAR T cell during searching event; Engage: the proportion of cells in the state that engaged as least one tumor cell; Output: the mean per-cell polyfunctional index; Coupling: the mean fraction of GzmB q(t) peaks occurring during engagement event; Killing: the proportion of engaged cells that killed at least one tumor cell. For each axis, values were standardized using the pooled mean and population standard deviation across all included states. Each vertex shows the mean z-score for the corresponding state.

We first examined whether the loss of killing competence was associated with impaired target searching. Behavioral analysis revealed a marked redistribution of cellular activity during exhaustion: exhausted CAR-T cells spent 56.7% of their observed time in a quiescent state, compared with 22.8% and 15.3% for resting and activated cells, respectively (Fig. 5c). The time spent searching also decreased relative to resting cells. Moreover, even when exhausted CAR-T cells entered the searching phase, their migration velocity was substantially reduced (Fig. 5d). Thus, exhaustion was associated with both reduced search activity and impaired migration during active searching, potentially limiting opportunities for target encounter. Following therapeutic rest, CAR-T cells exhibited substantial restoration of search activity and migration capacity. However, impaired target searching alone could not fully explain the loss of killing competence, as 25.9% of exhausted CAR-T cells engaged tumor cells without successfully eliminating them (Fig. 5b).

We next examined whether these cells retained the ability to coordinate molecular secretion with target engagement. Paired analysis of polyfunctional secretion indices during non-engaged and engaged phases revealed significant engagement-associated increases in molecular output in resting and activated CAR-T cells. In contrast, exhausted cells exhibited both reduced molecular activity and no significant engagement-associated increase, despite retaining the ability to encounter targets. This molecular responsiveness was partially restored following therapeutic rest (Fig. 5e). We further investigated how the GzmB secretion archetypes identified in Fig. 4 changed across functional states. The fraction of pulsatile secretors among GzmB-secreting cells increased from 32.3% in resting cells to 45.0% following activation. Exhaustion was associated with a profound loss of GzmB secretion, with 92.3% of exhausted cells exhibiting molecular abundance below the secretion threshold defined in Fig. 4e. Among the remaining secretion-positive cells, sustained secretion predominated, with markedly fewer cells exhibiting pulsatile secretion. Following therapeutic rest, the pulsatile fraction partially recovered to 30.3% (Fig. 5f). Consistent with these changes, the fraction of secretion peaks occurring during target engagement increased following activation, declined markedly during exhaustion and partially recovered following therapeutic rest (Fig. 5g).

To examine the relationship between individual functional characteristics and killing competence, we pooled single-cell measurements across functional states and evaluated the fraction of productive killers as a function of molecular abundance (GzmB, TNF-α and IFN-γ), polyfunctional secretion, search-phase migration velocity and GzmB secretion–engagement coupling (Fig. 5h). Killing competence increased with GzmB abundance across a broad range of molecular output, whereas TNF-α and IFN-γ exhibited more rapid increases at relatively low secretion levels. Similar nonlinear relationships were observed for secretion–engagement coupling and search-phase migration velocity, with limited further increases in killing competence at higher values. Polyfunctional secretion was also positively associated with killing competence. These observations suggest that although sufficient molecular output and behavioral activity are important for productive killing, increasing individual functional activities beyond certain levels does not necessarily confer further improvements in killing competence.

Integrating these behavioral, molecular and killing characteristics revealed distinct functional profiles across CAR-T states (Fig. 5i). Activated CAR-T cells exhibited a coordinated increase in target engagement, molecular output, secretion organization and killing competence, whereas exhaustion was associated with broad impairment across the serial-killing circuit. Following therapeutic rest, different functional characteristics recovered to varying degrees, with substantial restoration of target-search competence but only partial restoration of molecular output, secretion coordination and killing competence. Comparing individual recovery conditions further revealed distinct functional recovery profiles (Extended Data Fig. 8). Compared with IL-2-supported rest, both IL-7/IL-15 and dasatinib were associated with improved target encounter and killing outcomes. IL-7/IL-15 promoted greater migration velocity during searching, whereas dasatinib was associated with a higher fraction of pulsatile GzmB secretors despite relatively low polyfunctional secretion scores. These observations suggest that functional recovery is not simply a uniform reversal of exhaustion, but involves differential restoration of the interconnected behavioral and molecular processes that support serial killing.

## Discussion

Understanding how individual cells coordinate their molecular functions with dynamic behaviors remains a fundamental challenge in cell biology. Existing live-cell imaging methods can resolve migration, cell–cell interactions and functional outcomes, whereas molecular assays typically characterize accumulated secretion independently of these behaviors. Here, we developed digital molecular microscopy to bridge this gap by capturing molecular secretion from single cells on the move. By integrating live-cell imaging, high-sensitivity in situ multiplex single-molecule amplification, AI-assisted cell tracking and physics-constrained molecular reconstruction, dMM enables behavior-resolved molecular profiling of hundreds of individual cells per experimental condition without single cell compartmentalization. The spatial information preserved within extracellular molecular footprints enables the reconstruction of secretion histories along individual cell trajectories, transforming molecular secretion from an accumulated endpoint measurement into a spatially and temporally resolved dimension of live single-cell function.

Using dMM, we reveal CAR-T serial killing as a coordinated behavior-secretion circuit in which molecular output is temporally organized across successive target encounters. We identified two distinct GzmB secretion archetypes, pulsatile and sustained secretion, with markedly different associations with killing competence even among cells with high GzmB abundance. A particularly intriguing characteristic of serial killers was their secretion discipline: the ability to repeatedly deploy cytotoxic molecular bursts during target engagement while limiting secretion between successive encounters. Previous studies demonstrated that cortical actin recovery at the immunological synapse actively terminates lytic granule secretion, providing a potential mechanism for regulating cytotoxic molecular release^32^. CAR-dependent and tonic GzmB secretion have also been reported using an end-point immunoassay^33^. dMM extends these studies by directly visualizing extracellular molecular footprints deposited throughout successive CAR-T searching, engagement and killing events, revealing how cytotoxic secretion is organized over the entire serial-killing process. Restricting cytotoxic secretion to productive engagements may help preserve intracellular cytotoxic resources for subsequent killing events, whereas sustained secretion outside target engagement may represent less effective deployment of these resources.

These findings raise the possibility that the regulation of secretion initiation and termination, rather than simply the magnitude of molecular output, is an important determinant of serial-killing competence.

Durable immune-cell therapy requires more than acute cytotoxic activity. In CAR-T therapy, long-term efficacy is associated with cellular persistence and maintenance of functional competence, whereas terminal dysfunction and exhaustion limit sustained antitumor activity^6,31,34^. Our observations support a functional circuit in which highly migratory CAR-T cells repeatedly search for targets, engage them, generate molecular bursts, execute killing and resume searching. Exhaustion disrupts this organization at multiple stages: cells spend less time actively searching, migrate more slowly during searching, exhibit diminished molecular responsiveness upon target engagement and lose both cytotoxic secretion capacity and its temporal coordination. Insufficient molecular output may become a functional limitation during chronic antigen exposure, whereas greater secretion abundance does not necessarily confer better killing competence in secretion-proficient populations. Following therapeutic rest, search capacity was substantially restored, while secretion organization and serial-killing competence recovered only partially. Interestingly, IL-7/IL-15 and dasatinib restored different aspects of the serial-killing circuit, with dasatinib-associated improvements in killing competence observed despite relatively low polyfunctional secretion scores. Such differential recovery suggests that restoring CAR-T function may require re-establishing the coordination of multiple cellular processes rather than simply increasing effector activity.

More broadly, our findings add a dynamic single-cell perspective to the understanding of immune-cell functional fitness: effective serial killers are not simply hyperactive, but functionally disciplined, maintaining high search motility, limiting tonic secretion and concentrating molecular output around target engagement. This interpretation remains to be tested beyond the in vitro CD19 CAR-T model used here. Nonetheless, the ability to resolve secretion timing, location and behavioral context opens new opportunities for investigating how molecular signals regulate cellular functions and intercellular communication. Beyond CAR-T product optimization, dMM could be applied to TCR-T, NK-cell and other immune-cell responses^35,36^, as well as multicellular interactions within complex tumor microenvironments and organ-on-chip models^37,38^. In clinical applications, multidimensional functional profiling of patient-derived CAR-T products, including serial-killer frequency and behavior-secretion coupling, could provide candidate functional biomarkers for predicting therapeutic responses and cytokine-associated toxicities. Establishing these relationships will require validation in clinically characterized cohorts. By linking live cellular behaviors with their molecular secretion histories, dMM provides a broadly applicable microscopy and computational framework for investigating the molecular organization of dynamic cellular functions.

## Methods

### CAR-T cells and target cells

Primary human anti-CD19scFv-4-1BB-CD3ζ CAR (4-1BBζ-CAR) T cells derived from healthy donors were used as the cytotoxic immune-cell model. Experiments included CD19 CAR-T products bearing either 4-1BBζ or CD28ζ intracellular signaling domains. CAR-T cells were thawed and rested overnight in ImmunoCult-XF Cell Expansion Medium (Cat# 10981, Stem Cell Technologies) supplemented with IL-2 (200 IU/mL, Cat#200-02, Peprotech) in incubator (37°C/5% CO_2_) at a density of 1×10^6^ cells/mL. Before dMM experiments. For standard live-cell killing assays, CAR-T cells were co-cultured with RFP-expressing CD19-positive K562 target cells, which enabled their identification and assessment of killing outcomes during time-lapse microscopy. Unless otherwise stated, CAR-T and target cells were mixed immediately before loading into the dMM device. For most dMM killing assays, cells were loaded at 1:2 or otherwise indicated effector-to-target (E:T) ratio and imaged under standard mammalian cell-culture conditions.

### dMM microfluidic culture device and molecular capture surface

Digital molecular microscopy was performed in a microfluidic culture device consisting of a shallow cell-culture chamber assembled over an antibody-functionalized molecular capture surface. The chamber height was approximately 80 µm, limiting the vertical diffusion distance of secreted molecules while allowing cells to migrate and interact freely. During live imaging, CAR-T cells and target cells migrated and interacted within a shared culture chamber without individual-cell compartmentalization, allowing secreted proteins to be captured locally while cellular behavior was recorded. The molecular capture surface was prepared by immobilizing capture antibodies against selected secreted effector molecules. After antibody coating, surfaces were blocked with 10% FBS to reduce nonspecific adsorption and residual biotin/streptavidin-associated background. The microfluidic device was then assembled with the culture chamber and fluidic manifold before cell loading. The same field of view was imaged during live-cell acquisition and endpoint molecular detection, enabling registration of cellular trajectories with molecular footprints.

### Live-cell dMM imaging assay

CAR-T and target cells were loaded into the dMM device and imaged by time-lapse microscopy for 18–24 h at 10-15 min intervals. Imaging was performed using Nikon Yokogawa CSU-X1 Spinning Disk Confocal microscope, 10× magnification, with environmental control at 37 °C with 5% CO₂. Brightfield and fluorescence channels were acquired to identify CAR-T cells, target cells, cell phenotype and tumor-cell death. Live-cell staining was performed using fluorescence labeled antibodies or dyes compatible with CAR-T function and long-term imaging. For each field of view, live imaging recorded CAR-T migration, tumor-cell engagement, target-cell killing, detachment and re-search. After live imaging, the same device was processed for endpoint multiplex molecular footprinting. Live-cell and endpoint images were spatially registered using field-of-view coordinates and image landmarks.

### Endpoint multiplex molecular footprinting

After live-cell imaging, secreted proteins captured on the dMM surface were detected using endpoint multiplex in situ molecular amplification. The molecular footprinting assay used a sequential tyramide signal amplification-based immunoassay. For each marker, captured protein was labeled with a detection antibody, followed by enzyme-conjugated secondary labeling and fluorophore-conjugated tyramide amplification. After each amplification cycle, residual horseradish peroxidase activity was quenched and residual biotin/streptavidin-associated binding sites were blocked before the next marker was detected. Three-plex assays detected GzmB, TNF-α and IFN-γ. Endpoint molecular images were acquired after each staining cycle using fluorescence microscopy. The resulting extracellular molecular footprints were registered to live-cell images and analyzed using trajectory-guided spatial quantification and physics-constrained reconstruction.

### Analytical validation of multiplex molecular detection

Recombinant GzmB, TNF-α and IFN-γ were used to generate standard curves for multiplex molecular detection. Known concentrations of recombinant proteins (0.0625 pg/mL to 8 ng/mL) were applied to the capture surface within the microfluidic chamber for 30 min, detected by the sequential TSA workflow and imaged under endpoint molecular imaging conditions. Molecular signal was quantified as digital spot count after background correction. Limits of detection (LODs) were determined from the calibration curves using a signal threshold corresponding to the mean blank signal plus three standard deviations. Cross-reactivity was assessed by applying single recombinant analytes and measuring signal in all detection channels. Sequential multiplex compatibility was evaluated by measuring HRP quenching efficiency across H₂O₂ concentrations, antigen retention after quenching and residual background after biotin blocking.

### Biomimetic CAR activation assay

To validate single-cell secretion phenotyping under controlled CAR stimulation, biomimetic activation surfaces were prepared with CD19 antigen alone or CD19 together with ICAM-1. CD19 provided antigen-specific CAR stimulation, whereas ICAM-1 modeled adhesion-supported target engagement. CAR-T cells were seeded onto activation surfaces and incubated for 1, 2, 3 or 4 h before endpoint molecular footprint detection. Single-cell secretion profiles were extracted from endpoint molecular images and classified according to cytotoxic, communication-associated and polyfunctional molecular outputs. Gaussian mixture modeling was used to identify secretion-defined functional clusters. CD4/CD8 phenotype information was integrated with secretion profiles to evaluate phenotype-associated secretion states.

### AI-assisted cell identification and trajectory tracking

Live-cell image sequences were processed using an AI-assisted analysis pipeline for cell identification, classification and trajectory tracking. A Detection Transformer-based instance segmentation model was trained to identify CAR-T cells, target cells, dead cells and debris/artifacts from multichannel live-cell images. Predicted cell masks were subsequently used to initialize an adapted Segment Anything Model (SAM 2.1), which tracked individual cells across successive brightfield and fluorescence images. Cell trajectories were generated from the centroids of the resulting cell masks. Manual annotations were used as ground truth for model evaluation. Cell-identification performance was assessed using a confusion matrix across annotated classes. Tracking accuracy was quantified by centroid-to-centroid distance between predicted and manually annotated positions, absolute pixel-shift error per frame and accumulated tracking error over time. A frame-to-frame displacement threshold of 50 pixels was selected to reduce tracking errors while retaining the majority of cell trajectories. Tracking performance was further evaluated across functional behavior groups (Extended Data Fig. 3). Tracks with insufficient duration, poor segmentation quality, or unresolved cell identity were excluded from downstream reconstruction and functional analysis.

### Functional and behavioral annotation of CAR-T cells

Interactions between CAR-T Cells and target cells were annotated from time-lapse microscopy recording using a web-based application developed in-house. The application displays individual cell trajectories alongside the corresponding microscopy images and molecular measurements. Target engagement was defined as physical contact between a CAR-T cell and a target cell. Killing events were identified by changes in target-cell fluorescence, morphology and observable cell lysis following CAR-T engagement. CAR-T cells were assigned to four functional classes according to their observed engagement history and killing outcomes. Serial killers (SK) killed two or more target cells during the imaging period. One-killers (OneK) killed exactly one target cell. Contact-only cells (C) engaged one or more targets without observed killing. Non-contact cells (NC) did not engage any target cells during the observation period. Individual cell trajectories were additionally annotated according to four behavioral phases: quiescence, searching, contact and killing. Quiescence and searching described non-engaged intervals, distinguished by cellular migration behavior. Contact described physical engagement with a target, whereas killing described productive engagement intervals associated with observable target-cell damage or death. Detachment was annotated as a transition event. For behavior-associated molecular analyses, quiescent and searching intervals were collectively classified as non-engaged, whereas contact and killing intervals were collectively classified as engaged.

### Migration and engagement feature extraction

Cell-centroid positions were extracted from tracked live-cell image sequences. Instantaneous migration velocity was calculated from centroid displacement between consecutive frames divided by the corresponding frame interval. For each cell, p95 migration velocity was calculated as the 95th percentile of instantaneous velocity values across the trajectory to characterize high-end migratory capacity while reducing the influence of engagement-associated slowing. Behavior-specific mean migration velocities were additionally calculated for quiescent, searching, contact and killing intervals. Behavioral time fractions were calculated by dividing the duration of each annotated behavioral phase by the total annotated observation duration of the individual cell. Individual engagement duration was calculated as the combined duration of contact and killing intervals associated with the same target cell. Mean engagement duration was calculated for each CAR-T cell by dividing the sum of its individual engagement durations by the number of engagement events. Time to first target engagement was calculated from the start of imaging to the first detected CAR-T–target engagement event. Cells already engaged during the initial 30 min of imaging were excluded from this analysis.

### Trajectory-guided quantification of molecular abundance

Endpoint molecular footprints were spatially registered with recorded cell trajectories to quantify molecular abundance from individual moving cells. For each molecular channel, a trajectory-associated spatial mask was constructed by combining circular regions of interest centered at successive cell positions. Following background correction, molecular footprints were segmented using an intensity threshold. Integrated molecular abundance (Q) was calculated as

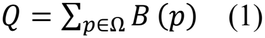

where B(p) is the background-corrected molecular intensity at pixel p, and Ω denotes the threshold-positive molecular footprint within the trajectory-associated mask. Overlapping regions within each mask were counted only once. Molecular abundance was expressed in arbitrary fluorescence units (a.u.). Behavior-associated molecular abundance was calculated by restricting the trajectory mask to positions associated with selected behavioral intervals. Accordingly, non-engaged molecular abundance (Q_non-engaged_) and engaged molecular abundance (Q_engaged_) were quantified from quiescent and searching intervals and from contact and killing intervals, respectively. When trajectories from different behavioral phases spatially overlapped, individual pixels could contribute to more than one behavior-specific mask. Behavior-associated molecular abundance therefore represents spatially associated molecular output rather than an exclusive temporal assignment of secretion.

### Physics-constrained kernel convolution reconstruction

Physics-constrained kernel convolution was used to reconstruct time-resolved secretion dynamics from endpoint molecular footprints and live-cell trajectories. The method models each tracked cell as a moving point source whose secreted molecules are captured on the underlying antibody-functionalized surface. Under diffusion-dominated transport, non-saturating capture and approximately irreversible surface binding, secretion during a short time window produces a spatial molecular response that can be described by a marker-specific capture kernel. The endpoint molecular footprint is modeled as the linear superposition of spatially shifted, unit-normalized kernels along the recorded cell trajectory. For each cell and molecular marker, the trajectory was discretized into time bins that matched the original cell imaging interval (15min) and total time frame *M*. The background-corrected intensities of *P* pixels within the reconstruction region were represented as an observation vector. The forward model was constructed in which the endpoint footprint was approximated by the linear accumulation of kernel-weighted secretion amplitudes:

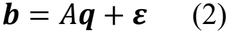

where **b** ∈ ℝ*^P^* contains the observed pixel intensities, A ∈ ℝ*^P^*^×*M*^ is the kernel matrix whose columns contain trajectory-shifted kernel responses, ***q*** ∈ ℝ*^M^* is the reconstructed secretion signal in each time bin, and ***ε*** ∈ ℝ*^P^* is the residual error. The secretion profile was recovered by solving a non-negative regularized inverse problem:

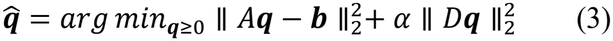

where *D* is a first-difference operator enforcing temporal smoothness and *α* is the regularization weight. We solved the optimization problem using projected gradient descent^39^, with α=0.01 for baseline reconstruction. The fitted coefficients were reported as reconstructed secretion signal per time bin in arbitrary units (a.u.). For each reconstruction, the forward-fitted footprint **b̂ = Aq̂** and residual map ***b* – b̂** were computed for model validation. Reconstructions were performed independently for each molecular channel using marker-specific kernels.

### Kernel calibration and robustness analysis

Marker-specific molecular capture kernels were empirically measured using minimally moving CAR-T cells on capture surfaces. Cells were pre-activated to increase molecular signal and imaged over a short 15 min secretion window. Cells used for kernel calibration were required to be stationary within a defined displacement threshold, spatially isolated from neighboring cells, free of saturated pixels and imaging artifacts and above a minimum signal-to-noise threshold. Individual footprints were centered, background-corrected, cropped within a fixed circular region and normalized to unit integrated intensity. Fifty normalized single-cell footprints per molecular marker were averaged to generate empirical kernels for GzmB, TNF-α and IFN-γ. Empirical kernels were fitted using isotropic two-dimensional Gaussian functions. The fitted Gaussian kernels were normalized to unit integrated intensity before reconstruction. To validate the kernel model, kernel size was compared with total integrated molecular signal across single-cell footprints. Kernel width was largely independent of total molecular intensity, supporting the assumption that secretion amplitude scales footprint intensity without substantially altering kernel shape. Forward pcKC fits were compared using empirical and Gaussian-fitted kernels by analyzing fitted molecular maps, residual maps and trajectory-binned cumulative molecular signal. Sensitivity to regularization was assessed by sweeping α values and comparing footprint residuals, reconstructed secretion profiles and temporal smoothness. Sensitivity to kernel-size uncertainty was assessed by scaling fitted Gaussian kernel widths from 0.7 to 1.3 times their fitted values while maintaining unit integrated intensity. Gaussian-fitted kernels and a regularization weight of 0.01 were used for subsequent analyses.

### Reconstruction confidence index

Because endpoint footprints do not directly encode time, accurate forward fitting alone does not guarantee temporal identifiability. To estimate reconstruction reliability, a confidence index was calculated by combining model-fit quality with trajectory-based spatial identifiability. For each time bin, spatial identifiability was calculated as one minus the mean cosine similarity between its shifted kernel and the kernels at all other trajectory time points. High overlap indicates that multiple secretion histories could generate similar endpoint footprints, reducing temporal confidence. Local model-fit quality was calculated as one minus the kernel-weighted normalized local residual, with negative values set to zero. The per-bin confidence index combined these two terms as:

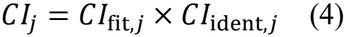

so that high confidence required both good local fit and sufficient spatial separability. These indices are descriptive diagnostic scores, not statistical confidence intervals. A cell-level confidence score was also calculated by combining global endpoint fit quality with average trajectory identifiability. Reconstructed secretion values with low confidence were interpreted cautiously and excluded from selected quantitative analyses where indicated.

### Secretion feature extraction and polyfunctional secretion index

Trajectory-associated molecular intensities were extracted from background-corrected endpoint molecular images using cell-centered circular regions of interest. Median ROI intensities were clipped to non-negative values and transformed as: *log*_10_(*x* + 1). For pooled single-cell analyses, each molecular channel was z-scored across all trajectory time points and cells within the analyzed dataset. A polyfunctional secretion index was calculated by integrating cytotoxic and communication-associated molecular outputs:

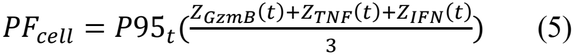

This cell-level p95 index captured high-end polyfunctional molecular output while preserving single-cell heterogeneity. Migration–polyfunction maps were generated by plotting p95 migration z score against polyfunctional secretion z score. Quadrants were defined relative to zero z score, and quadrant enrichment was quantified across functional groups.

### Target-density perturbation assay

To determine whether target availability was sufficient to increase serial-killing frequency, CAR-T cells were co-cultured with CD19-positive K562 target cells across a range of effector-to-target ratios: 2:1, 1:1, 1:2, 1:4 and 1:8. Live-cell dMM imaging was performed under otherwise matched conditions. CAR-T cells were classified as serial killers, one-killers, engagement-only cells or non-engaged cells. Functional composition was compared across target densities, and serial-killer fraction was plotted as a function of effector-to-target ratio.

### Identification of GzmB secretion archetypes

Temporal GzmB secretion archetypes were characterized using pcKC-reconstructed secretion profiles and segmentation-derived total GzmB molecular abundance (Q). Secretion peaks were identified from reconstructed GzmB secretion-rate profiles using a predefined peak-detection criterion. Candidate secretion peaks were identified as local maxima within contiguous segments of GzmB_q_gauss (reconstructed secretion-rate). Peak prominence was defined as the difference between the peak height and the higher of the two flanking minima. Peak candidates with a prominence lower than 5590 were excluded. Peak width was then measured between the two crossing at half-prominence. Peaks width lower than 30 min were excluded. Within each segment, the remaining candidates were evaluated in order of decreasing prominence and retained only if their peak times were at least 10 min from any previously retained Peak. Peak frequency was calculated as the number of detected peaks divided by the observation duration in hours. Individual cells were mapped according to total GzmB abundance and secretion peak frequency. Cells with Q < 3×10^5^ secretion threshold were classified as Non-Secretory. Secretion-positive cells were further divided into high-abundance (HQ) and low-abundance (LQ) populations (Q = 1×10^7^ AU). A peak-frequency threshold of 0.2 peaks×h⁻¹, corresponding approximately to the median peak frequency, was used to distinguish high-pulsatility (HP) and low-pulsatility (LP) populations. Within the high-GzmB-abundance population, HP and LP cells were characterized as pulsatile and sustained secretors, respectively. Functional-class composition was quantified for abundance-defined and secretion-archetype-defined populations. Reconstructed secretion rates and trajectory-associated molecular intensities of representative cells were visualized as standardized heatmaps.

### CAR-T state-transition model

An in vitro CAR-T state-transition model was used to profile rested, activated, exhausted and recovered functional states. CAR-T cells were thawed on day 0 and rested overnight in previously described cytokine-containing medium. On day 1, a subset of rested cells was assayed by dMM after mixing with CD19-positive K562 targets at a ratio of 1:2. The remaining CAR-T cells were activated by co-culture with K562 target cells at a ratio of 1:1 through co-culturing. After three days of antigen stimulation, co-cultured cells were collected, and residual K562 target cells were removed by negative-selection magnetic beads. The CAR-T cells were then sampled for day 3 activated-state dMM analysis. The remaining cells were rebalanced with fresh K562 target cells at a 1:1 ratio to continue repeated antigen stimulation. Additional dMM assays were performed on day 7, day 10 and day 13 to capture activation-to-exhaustion transitions. On day 13, cells were split into recovery/rest conditions, including continuous antigen exposure, IL-2 rest, IL-7/IL-15 rest and dasatinib treatment. After three additional days, day 16 cells were analyzed by dMM to compare recovery-state functional composition, migration, engagement and secretion modules.

### Dasatinib and cytokine-supported recovery assays

To compare different strategies for restoring CAR-T function following repeated antigen stimulation, exhausted CAR-T cells were cultured under IL-2-supported rest (200 IU/mL), IL-7(585 IU/mL, CAT# 200-07, PeproTech)/IL-15(143.5 IU/mL, CAT# 200-15, PeproTech)-supported rest or dasatinib treatment (100 nM, CAT# S1021, Selleck Chemicals). IL-2-supported culture served as the standard culture control. Dasatinib was used to transiently inhibit CAR signaling. Following three days of treatment, functional recovery was assessed using the same dMM imaging and molecular footprinting workflow. Recovery was evaluated by functional-class composition, behavioral time fractions, migration velocity, time to first target engagement, molecular abundance, polyfunctional secretion index and engagement-associated secretion dynamics. Recovery conditions were pooled for the overall state-transition analysis in Fig. 5 and analyzed separately to compare treatment-associated functional changes in Extended Data Fig. 8.

### Image-based immunophenotyping

CAR-T phenotype was measured by image-based staining. Memory and differentiation states were assessed using CCR7 (CAT# 353216, BioLegend), CD45RA (CAT# 304108, Biolegend), and CD45RO (CAT# 304210, BioLegend). Activation and exhaustion-associated phenotypes were assessed using CD25 (CAT# 302610, BioLegend), CD69 (CAT# 310919, BioLegend), PD-1 (CAT# 329905, BioLegend) and LAG-3 (CAT# 369325, BioLegend). All the antibodies are diluted by phosphate-buffered saline (CAT# 10010023, Gibco) with a ratio of 1:100 before the 30min incubation with cells. After the staining, cells were washed three times and resuspended in IL-2 added T Cell expansion medium. For selected dMM experiments, endpoint or live-compatible phenotype staining was registered to the same cells analyzed for migration, killing and secretion. Image-based phenotype staining was analyzed by extracting fluorescence intensity from cell-centered regions of interest and applying marker-specific positivity thresholds.

### Single-cell RNA-seq analysis

Single-cell RNA sequencing was performed on non-activated and K562-activated CAR-T cells to provide complementary molecular characterization of the functional characteristics observed using dMM. Samples were labeled using hashtag oligonucleotides and processed using the 10x Genomics platform. Gene-expression matrices were generated using Cell Ranger, followed by quality filtering, normalization, dimensionality reduction and clustering using Seurat package (version 5.1.0). Sample identities were assigned using hashtag demultiplexing. Four CD8⁺ clusters (clusters 6, 7, 8 and 12) were identified based on CD8A and CD8B expression. Their relative composition was compared between non-activated and activated populations. Gene-expression bubble plots were generated for curated marker genes. A killer-like cluster was annotated based on cytotoxic and effector-associated transcriptional programs. Single-sample gene set enrichment analysis (ssGSEA) scores for cytotoxicity, polyfunctionality, migration and exhaustion were calculated using the gene set variation analysis (GSVA) R package.

### Statistical analysis

Statistical analyses were performed using GraphPad Prism. For single-cell distributions, non-parametric tests were used unless otherwise indicated. Individual CAR-T cells were the observational units for cell-level functional, behavioral and molecular comparisons unless otherwise indicated. Paired two-sided Student’s t-test were used for within-cell comparisons of non-engaged and engaged molecular measurements, whereas unpaired tests were used for comparisons between independent cell populations. Comparisons between two groups were performed using Mann–Whitney U test/two-sided unpaired test. Comparisons among multiple groups were performed using Kruskal–Wallis test with Dunn’s multiple-comparison correction/ANOVA with post hoc correction. P values are reported in the figures or figure legends, with significance thresholds defined as *P < 0.05, **P < 0.01, ***P < 0.001 and ****P < 0.0001. Single-cell sample sizes, donor numbers and independent experimental replicates are indicated in figure legends. Cells and trajectories were excluded from individual analyses according to the relevant tracking, imaging and analysis-specific eligibility criteria.

## Data availability

Source data underlying the figures will be provided upon publication. Processed single-cell feature tables, molecular footprint measurements and reconstructed secretion profiles will be available from the corresponding author upon reasonable request. Owing to their large file sizes, raw live-cell imaging datasets will be shared upon reasonable request where feasible. Single-cell RNA-seq data have been deposited in the Gene Expression Omnibus (GEO) under accession number GSE306574.

## Code availability

Custom code for AI-assisted tracking, pcKC reconstruction, secretion feature extraction and figure generation will be made available upon publication or upon reasonable request during peer review. Trained model weights and example analysis notebooks will be provided where feasible.

## Acknowledgements

This work was supported by the National Institutes of Health (NIH) under grant R21GM151528 (to K.K.). Y.M. was supported by National Institutes of Health (NIH) grant R35GM160372, National Science Foundation (NSF) grants DBI-2526948, IIS-2500960, and DMS-2610731. R.W. was supported by National Institutes of Health (NIH) grant R35GM160372.

## Author contributions

Y.S., K.K., W.C. and Y.M. conceptualized and supervised the project. Y.S. conceived and developed the dMM technology, including the microfluidic imaging platform and molecular detection assays. Y.S., Y.F., R.Z., L.Z. and J.H. conducted experiments, developed and characterized the assays, and performed data analysis. R.W., Y.M. and Y.S. developed the pcKC computational algorithm. H.Z., P.P. and J.H. developed the AI-assisted cell identification, tracking and segmentation algorithms. Y.F. developed the web-based cell annotation platform. X.Y. performed the single-cell RNA sequencing analysis. Y.F., C.B. and Y.S. performed the statistical and integrated functional data analyses. A.D.S. and B.H.S. supported the development of the molecular detection assay. L.L. and N.L. contributed to cell-based assay development and experimental protocol establishment. W.C., Y.S., X.Y. and M.Y. guided the biological investigation, hypothesis development and interpretation of the findings. K.K. and W.C. funded the study. Y.S. wrote the manuscript with input from K.K., W.C. and Y.M. All authors reviewed and edited the manuscript.

---

**Extended Data Fig. 1.**
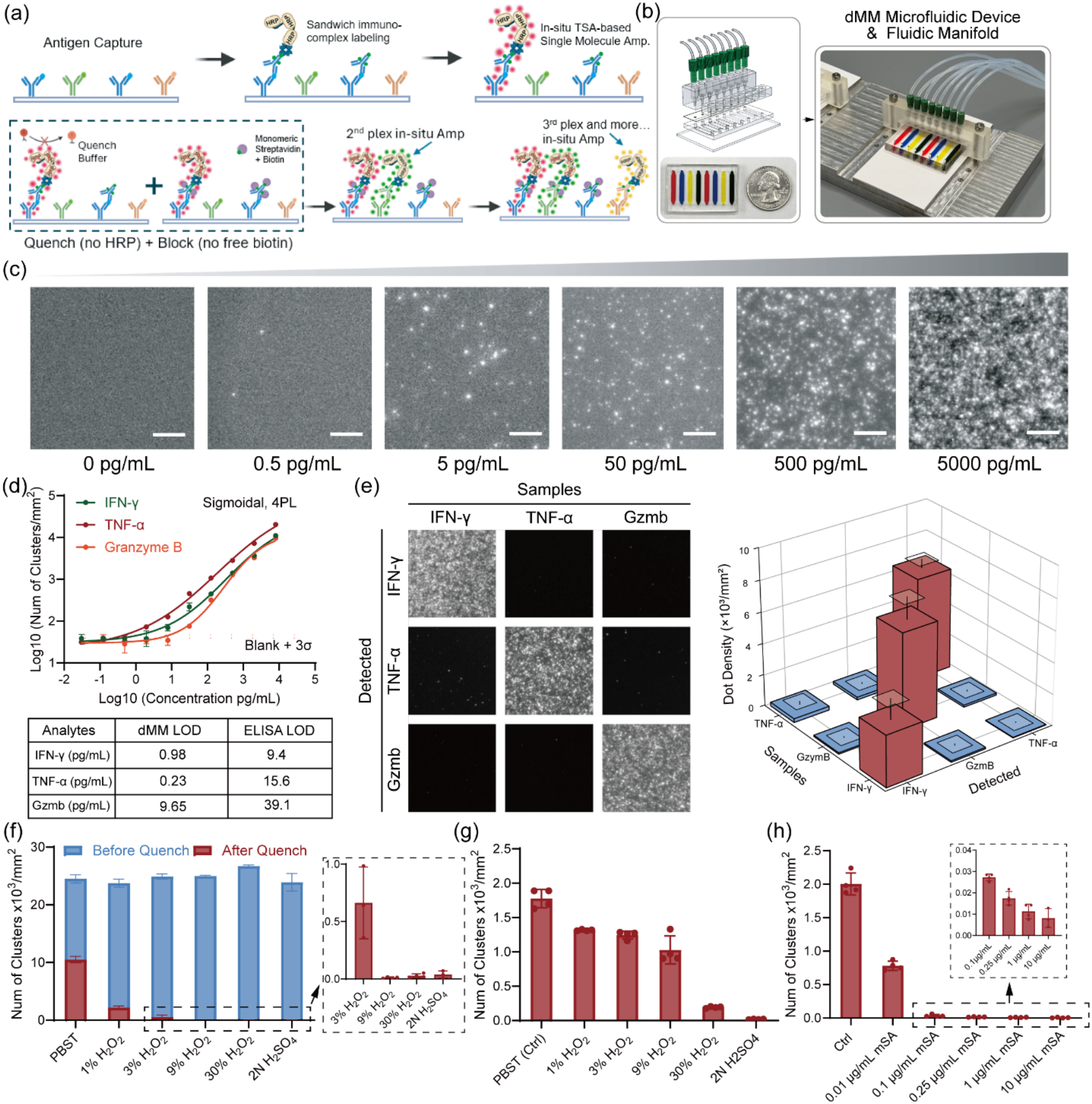
Validation of multiplex in situ digital molecular detection. **a**, Workflow of the sequential tyramide signal amplification (TSA)-based dMM molecular detection assay for in situ single-molecule protein imaging on the dMM capture surface. Iterative rounds of immunolabeling, amplification, quenching and blocking enable multiplex endpoint molecular footprint detection. **b**, Representative photograph of the dMM microfluidic culture device and fluidic manifold system. **c**, Representative images of TSA-amplified molecular signals generated from known concentrations of recombinant TNF-α. **d**, Calibration curves for multiplex molecular detection of GzmB, TNF-α and IFN-γ obtained under volume- and time-constrained microfluidic conditions (sample volume <5 µL; 30-min incubation), with limits of detection benchmarked against corresponding commercial ELISAs. **e**, Cross-reactivity characterization of the 3-plex molecular detection assay. **f**, Residual HRP-mediated amplification following treatment with different enzyme-quenching solutions. **g**, Antigen-associated molecular signal retained following treatment with different quenching solutions. **h**, Reduction of residual biotin-associated molecular background through monomeric streptavidin blocking.

**Extended Data Fig. 2.**
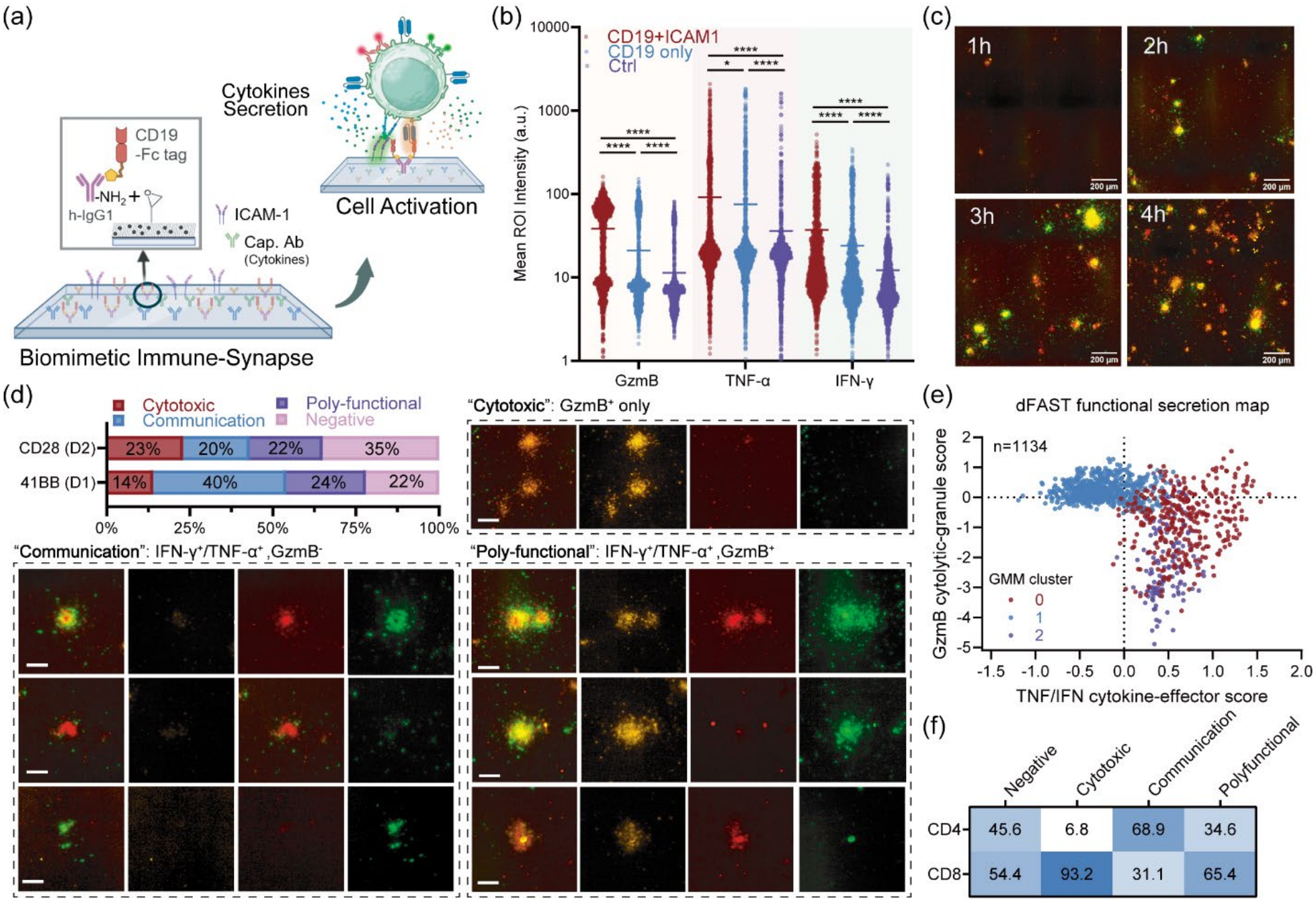
Multiplex single-cell secretion profiling under biomimetic CAR activation. **a**, Schematic of the biomimetic CAR activation surface presenting CD19 antigen and ICAM-1 together with molecular capture antibodies, enabling adhesion-supported CAR activation and in situ secretion footprinting. **b**, Single-cell molecular footprint intensities for GzmB, TNF-α and IFN-γ under CD19 and ICAM-1 co-presentation, CD19-only stimulation and control conditions. **c**, Representative multiplex molecular footprint images collected at 1, 2, 3 and 4 h of on-chip activation, showing time-dependent accumulation of secreted molecular signals. **d**, Composition of secretion-defined molecular phenotypes in two CAR-T populations (4-1BBζ and CD28ζ), together with representative molecular footprints of cytotoxic-like, communication-like and polyfunctional secretors. **e**, Gaussian mixture model clustering of single-cell secretion profiles (n = 1,134 cells) based on GzmB-associated cytotoxic and TNF-α/IFN-γ-associated communication scores. **f**, CD4⁺ and CD8⁺ cell composition across secretion-defined molecular phenotypes.

**Extended Data Fig. 3.**
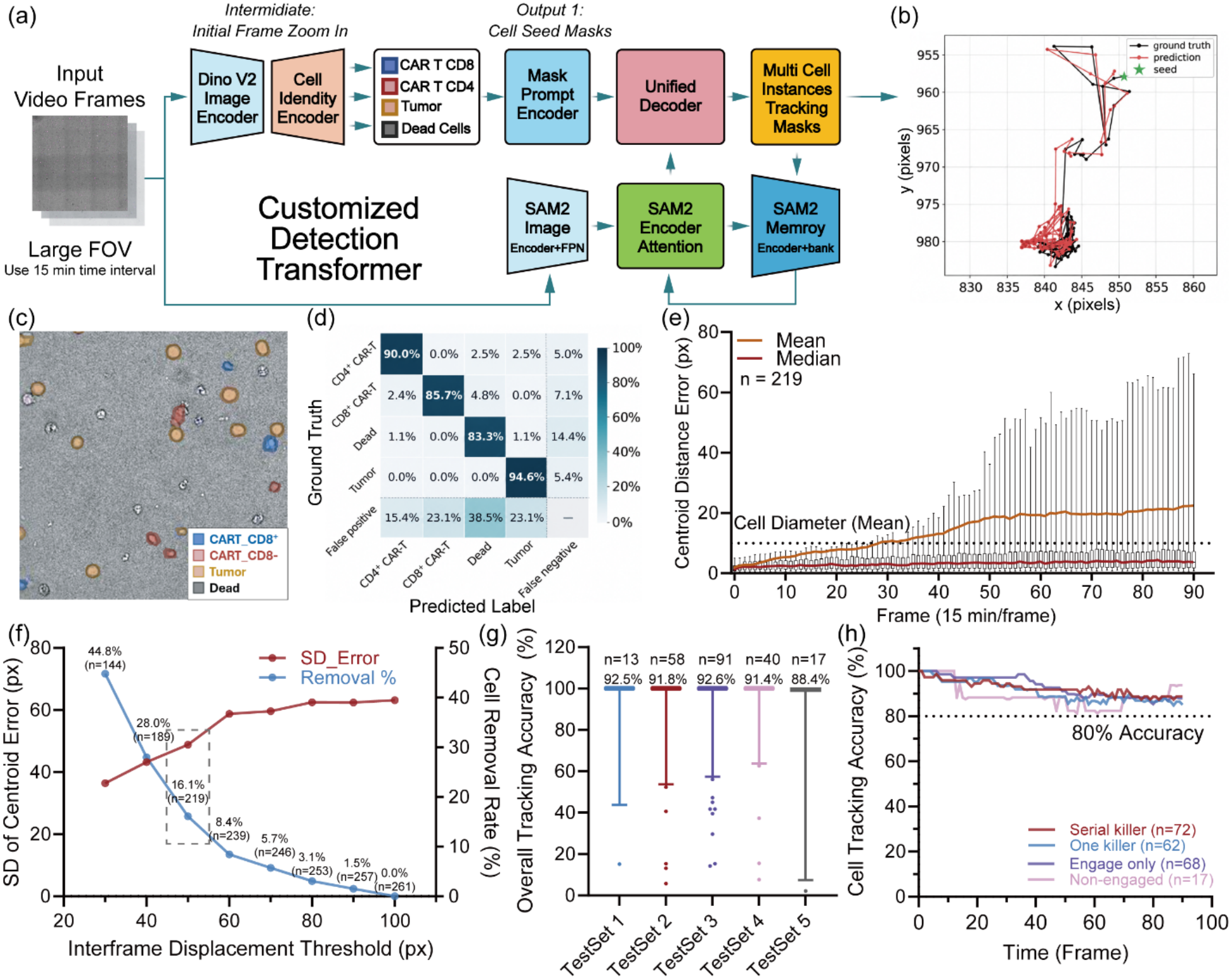
Validation of AI-assisted cell identification and trajectory tracking. **a**, Architecture of the AI-assisted image-analysis pipeline for cell identification, classification and trajectory tracking from live-cell dMM imaging data. **b**, Representative cell trajectories from model prediction and manual ground truth. Centroid-to-centroid distance was used to quantify tracking accuracy. **c**, Representative annotated image showing training categories, including CD8⁺ CAR-T cells, CD8⁻ CAR-T cells, K562 target cells, dead cells and debris. **d**, Confusion matrix summarizing cell-identification performance across classes. **e**, Frame-resolved tracking error quantified by the centroid distance between predicted and manually annotated cell positions (n = 219 cells), with the mean cell diameter shown as a spatial reference. **f**, Optimization of trajectory-quality screening using a frame-to-frame displacement threshold. Trajectories containing interframe displacements exceeding the specified threshold were excluded. The standard deviation of centroid-distance error (left axis) and percentage of removed cell trajectories (right axis) were evaluated across displacement thresholds. A threshold of 50 pixels was selected to reduce tracking error variability while retaining the majority of tracked cells. g, Overall cell-tracking accuracy across five live-cell test datasets. h, Frame-resolved cell-tracking accuracy across four functional groups: serial killers, one-killers, engagement-only cells and non-engaged cells.

**Extended Data Fig. 4.**
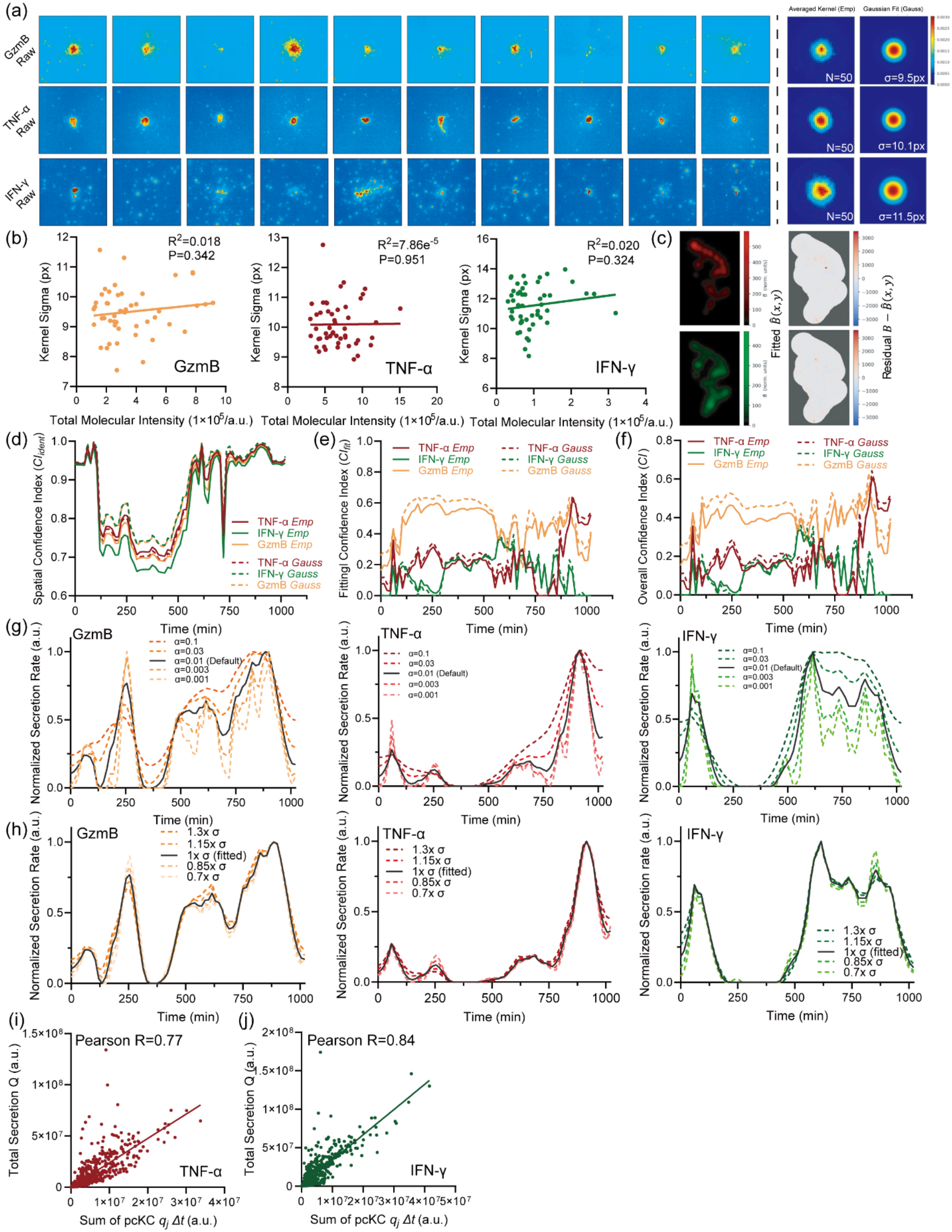
Experimental kernel characterization and robustness of pcKC reconstruction. **a**, Representative molecular secretion footprints from ten minimally moving CAR-T cells measured over a 15-min secretion interval for each molecular marker, together with empirically measured cell-averaged secretion kernels (n = 50 cells per marker) and corresponding two-dimensional Gaussian-fitted kernels for GzmB, TNF-α and IFN-γ. **b**, Relationship between molecular capture kernel width and total integrated molecular intensity for the three markers, showing weak dependence of kernel size on secretion abundance. **c**, pcKC-reconstructed molecular footprints (B̂) and corresponding residual maps (B − B̂) for TNF-α and IFN-γ using Gaussian-fitted capture kernels. **d–f**, Comparison of reconstruction confidence obtained using empirical and Gaussian-fitted capture kernels for GzmB, TNF-α and IFN-γ, including trajectory-based spatial identifiability (CI_ident, **d**), local model-fit quality (CI_fit, **e**) and the combined reconstruction confidence index (CI, **f**). **g**, Regularization-parameter (α) sweep for pcKC reconstruction across the three molecular markers, illustrating the effect of regularization strength on reconstructed secretion dynamics. **h**, Sensitivity of pcKC reconstruction to Gaussian kernel width. Kernel widths were isotropically scaled from 0.7σ to 1.3σ, with each perturbed kernel renormalized to unit integral. **i**,**j** Correlations between temporally integrated pcKC-reconstructed secretion rates (Σⱼ qⱼ Δt) and total secretion abundance (Q) quantified by trajectory-guided molecular footprint segmentation for TNF-α (Pearson’s r = 0.77) and IFN-γ (r = 0.84) across 616 tested CAR-T cells.

**Extended Data Fig. 5.**
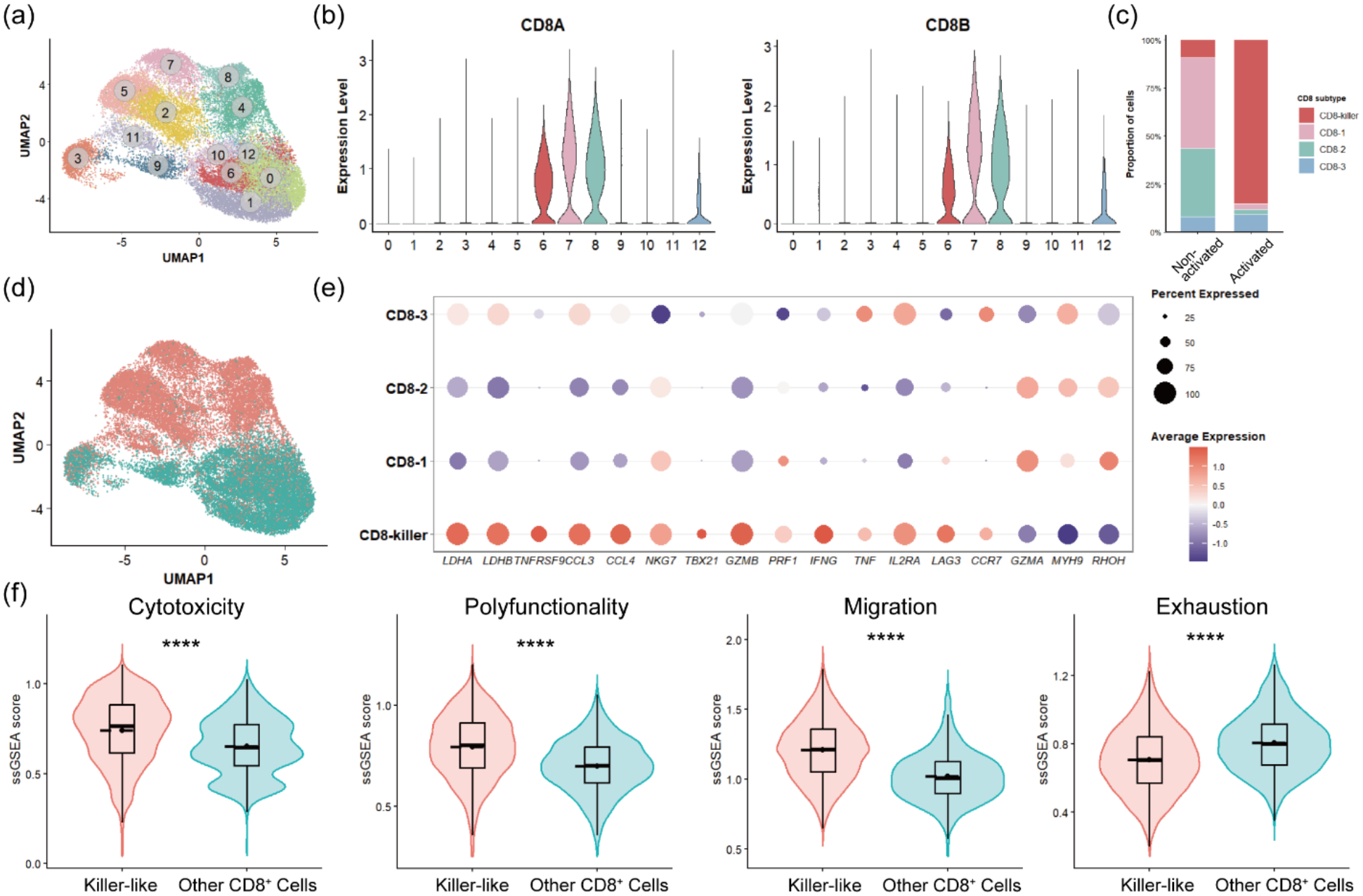
Transcriptomic programs associated with migratory and cytotoxic CAR-T functional characteristics. **a**, UMAP visualization of single-cell transcriptomes from non-activated and activated CAR-T cells, identifying 13 transcriptional clusters. **b**, Expression of CD8A and CD8B across transcriptional clusters, identifying four CD8⁺ clusters (clusters 6, 7, 8 and 12). **c**, Relative composition of the four CD8⁺ transcriptional subpopulations in non-activated and activated CAR-T cells, showing expansion of the killer-like CD8⁺ subpopulation following antigen activation. **d**, UMAP visualization of CAR-T cells color-coded by activation condition, assigned using sample-specific hashtag labeling. **e**, Gene-expression bubble plot of the four CD8⁺ transcriptional subpopulations, highlighting cytotoxic, activation, polyfunctionality, migration and exhaustion-associated genes. Bubble size and color represent the percentage of cells expressing each gene and scaled average expression, respectively. **f**, Single-sample gene set enrichment analysis (ssGSEA) scores for cytotoxicity, polyfunctionality, migration and exhaustion in the killer-like CD8⁺ subpopulation compared with the remaining CD8⁺ subpopulations. The selected genes used to calculate each functional signature are listed in extended Table 1.

**Extended Data Fig. 6.**
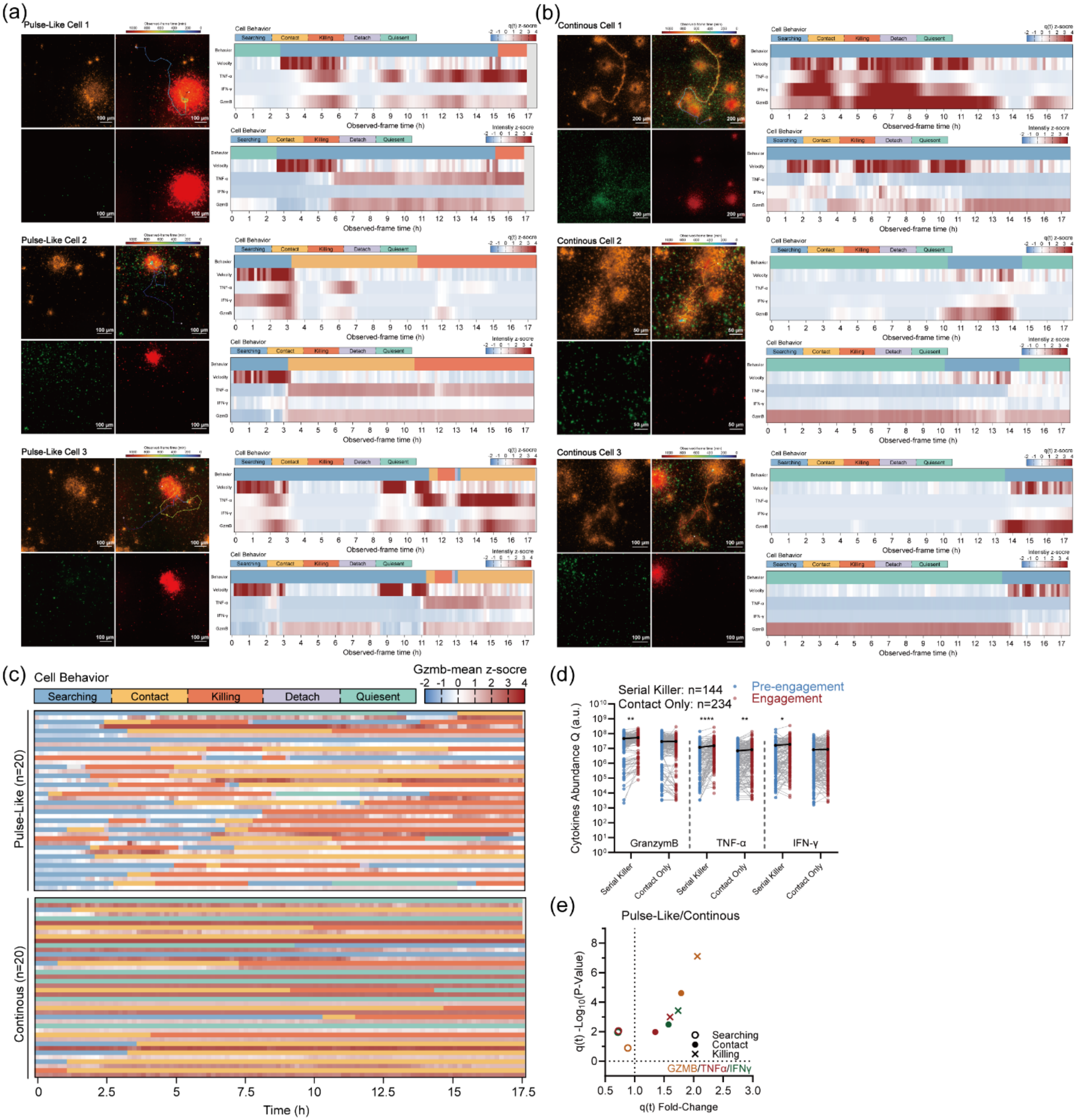
Representative molecular footprints and supporting analysis of distinct CAR-T secretion archetypes. **a,** Pulsatile secretion archetype. **b,** Sustained secretion archetype. **c,** Behavior-annotated heatmaps of corresponding trajectory-associated molecular intensities, I(t), for the same individual CAR-T cells, illustrating distinct pulsatile and sustained secretion archetypes (n = 20 cells per archetype). **d,** Paired comparison of behavior-associated molecular abundance (Q) between non-engaged (quiescent and searching) and engaged (contact and killing) phases for GzmB, TNF-α and IFN-γ in serial killers (n = 144) and contact-only cells (n = 234). Only resting and activated CAR-T cells exhibiting both behavioral phases were included. **e,** Behavioral-phase-specific fold changes in reconstructed secretion rates, q(t), between high-pulsatility and low-pulsatility secretors within the high-GzmB-abundance population. Fold changes and corresponding statistical significance are shown for GzmB, TNF-α and IFN-γ during searching, contact and killing.

**Extended Data Fig. 7.**
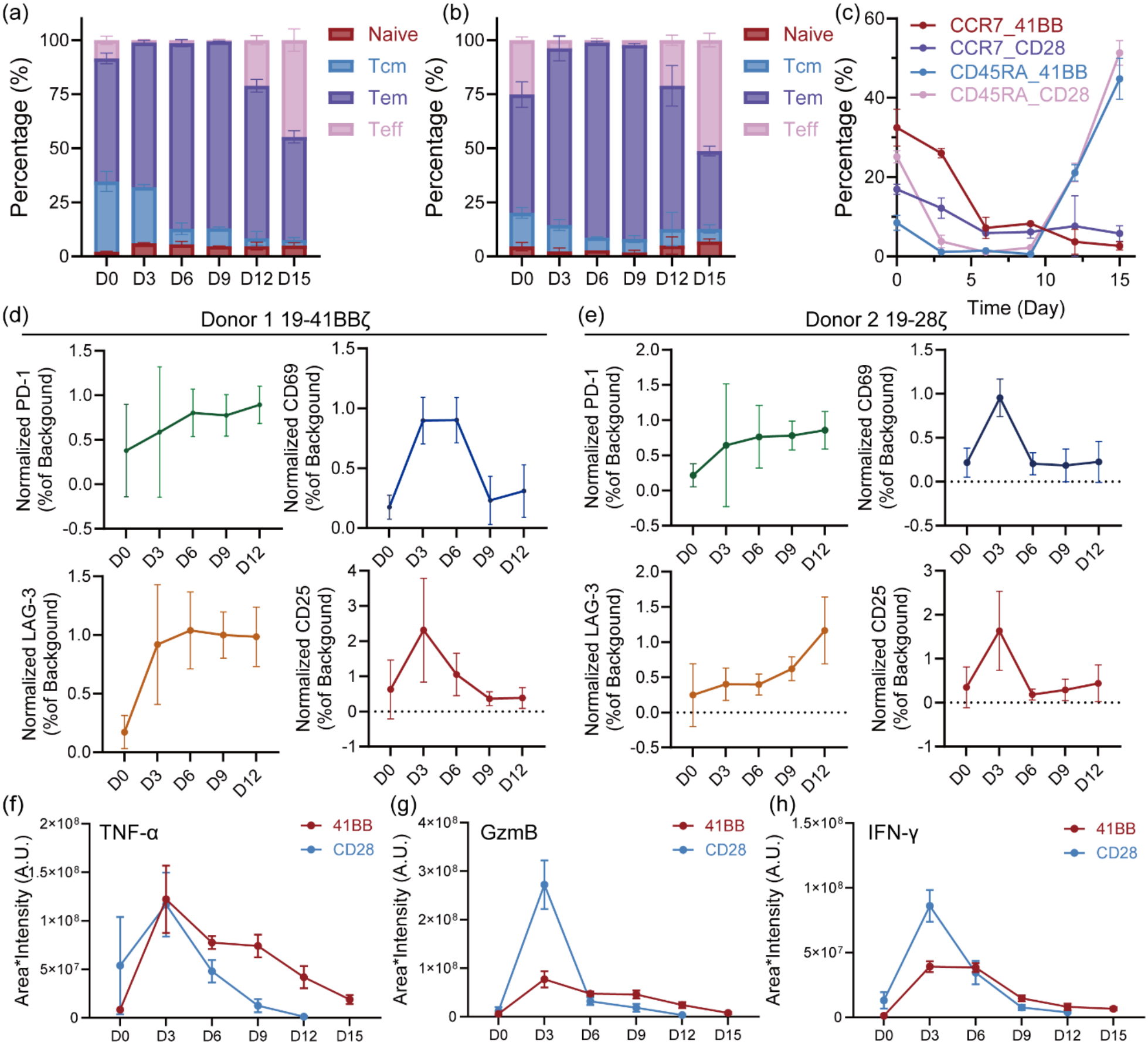
Longitudinal phenotype and secretion changes during CAR-T state transitions. **a**,**b** Longitudinal changes in CAR-T memory/effector composition for donor 1 (19-41BBζ) and donor 2 (19-28ζ) across the in vitro state-transition model, showing shifts in naïve, central-memory (T_cm_), effector-memory (T_em_) and terminal effector-like (T_eff_) populations. **c**, Longitudinal expression of CCR7 and CD45RA across the state-transition model, showing dynamic changes in memory- and differentiation-associated phenotypes during activation and exhaustion. **d**,**e** Longitudinal expression of activation markers CD25 and CD69, and exhaustion-associated markers PD-1 and LAG-3, during antigen activation and repeated antigen challenge. **f**-**h** Longitudinal cumulative molecular secretion of TNF-α, GzmB and IFN-γ measured by dMM across the state-transition model, showing dynamic secretion remodeling during activation and exhaustion.

**Extended Data Fig. 8.**
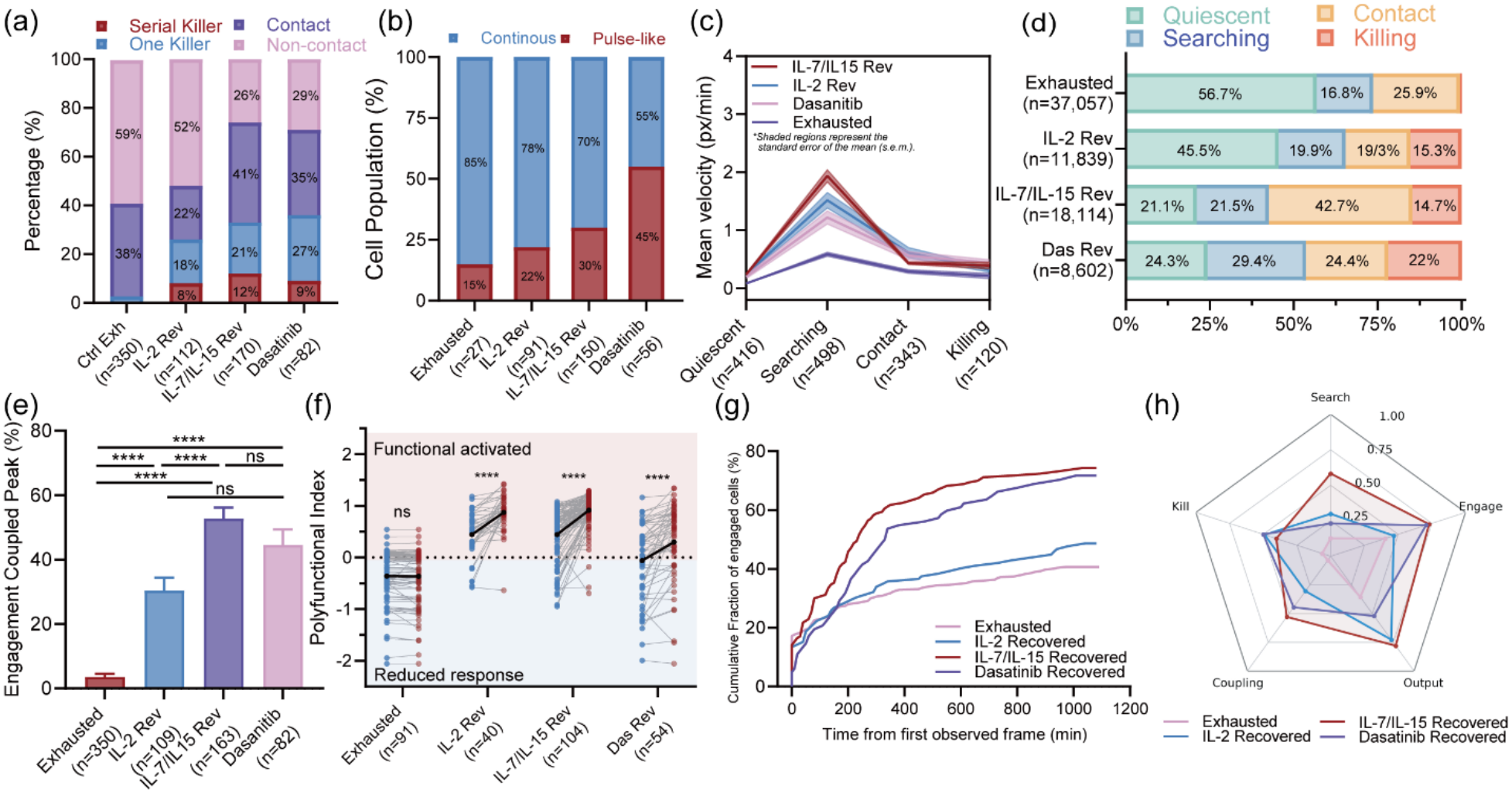
Distinct functional recovery profiles following CAR-T rest. **a,** Functional-class composition of exhausted cells and cells subjected to IL-2, IL-7/IL-15 or dasatinib recovery. **b,** Fractions of pulsatile and sustained GzmB secretors among the secretion-positive cells. **c,** Behavior-specific migration velocities. **d,** Distribution of annotated behavioral phases. **e,** Engagement-associated secretion peak fractions. **f,** Paired comparison of non-engaged and engaged PFI. **g,** Cumulative observed fraction of cells engaging a target as a function of elapsed imaging time. **h,** Integrated functional profiles summarizing target search, engagement, molecular output, secretion coupling and killing.

**Extended Table 1.** Gene sets used for single-cell functional signature analysis. Curated gene sets used to calculate cytotoxicity, polyfunctionality, migration and exhaustion-associated single-sample gene set enrichment analysis (ssGSEA) scores for CD8⁺ CAR-T cell subpopulations in Extended Data Fig. 5f.

| **Functional signature** | **Number of genes** | **Gene symbols** |
|---|---|---|
| Cytotoxicity | 6 | IFNG, PRF1, FASLG, TNFRSF9, GZMB, TNF |
| Polyfunctionality | 17 | CD2, CD27, FASLG, TGFB1, HAVCR2, TNFRSF9, CCL3, CCL4, CSF1, CSF2, GZMB, IFNG, LAG3, HOPX, CRTAM, LTA, TIGIT |
| Migration | 15 | CCR7, S1PR1, VCAM1, ICAM1, ACTB, RAC1, CDC42, RHOA, ACTN1, ACTR3, EZR, FMNL1, GSN, MYO1G, RAP1A |
| Exhaustion-associated states | 20 | PDCD1, LAG3, TOX, TCF7, BCL6, SLAMF6, CXCR3, LEF1, CD28, NT5E, XCL1, CXCR5, HAVCR2, ENTPD1, CX3CR1, GZMB, TBX21, PRF1, CD101, CD244 |

